# A glycation-sensitive DJ-1–CYB5B axis drives steatotic liver disease

**DOI:** 10.64898/2026.12.09.772666

**Authors:** Reena Kumari, Nicolae Ciobu, Kaila Nishikawa, Fairooz Nawer, Jeevotham S. Kumar, Praveen Kumar Guttula, Kirti Agrawal, Aiden M. Phoebe, Rahaf Sarrar, Valen Chapel, Monica Rodriguez-Silva, Marta Pardo, Yang Xiao, Joyce Ogidigo, Zhipeng Meng, James J. Galligan, Yael David, Manas R. Gartia, Viraj R. Sanghvi

**Affiliations:** Herbert Irving Comprehensive Cancer Center, Columbia University Irving Medical Center, New York, NY, USA; Sheila and David Fuente Graduate Program in Cancer Biology, Sylvester Comprehensive Cancer Center, University of Miami Miller School of Medicine, Miami, FL, USA; Chemical Biology Program, Memorial Sloan Kettering Cancer Center, New York, NY, USA; Tri-Institutional PhD Program in Chemical Biology, New York, NY, USA; Department of Mechanical and Industrial Engineering, Louisiana State University, Baton Rouge, LA, USA; Department of Pharmacology and Toxicology, College of Pharmacy, University of Arizona, Tucson, Arizona, USA; Department of Molecular and Cellular Pharmacology, Leonard M. Miller School of Medicine, University of Miami, Miami, FL, USA; Columbia University Digestive and Liver Disease Research Center, New York, NY, USA; Department of Medicine, Columbia University, New York, NY, USA; Institute of Human Nutrition, Naomi Berrie Diabetes Center, Columbia University Irving Medical Center, New York, NY, USA; Department of Psychobiology, University of Valencia; Interuniversity Research Institute for Molecular Recognition and Technological Development (IDM), Valencia, Spain

**Author notes:** Correspondence and requests for materials should be addressed to: Viraj R. Sanghvi, Department of Medicine, Herbert Irving Comprehensive Cancer Center, Columbia University Medical Center, 650 W 168th St, New York, NY 10032, USA.

## Abstract

Methylglyoxal (MGO) drives non-enzymatic protein glycation, accumulates in obesity, and worsens metabolic disease — predicting that impairing MGO detoxification should aggravate it further. We find the opposite for DJ-1, which guards against MGO adduction: its loss protects mice from Western diet–induced obesity, hepatic steatosis, fibrosis, and steatosis-driven hepatocarcinogenesis. Protection is hepatocyte-autonomous and reflects destabilization of a small set of MGO client proteins rather than global glycative stress. These clients are enriched for lipid uptake and storage, and germline *Dj-1* loss reduces intestinal lipid assimilation while its hepatic loss selectively depletes triglycerides — predominantly mono- and polyunsaturated long-chain species. Foremost, however, is CYB5B, the obligate electron donor for the MASLD determinant mARC1: MGO adducts R28 and R35 within its heme-binding region, driving cross-linking at the expense of the functional monomer and impairing mARC1 activity. Wild type CYB5B restores lipid accumulation in DJ-1-deficient hepatocytes, whereas a glycation-mimetic mutant does not, and hepatic *Cyb5b* silencing phenocopies *Dj-1* loss. A covalent DJ-1 inhibitor depletes CYB5B and blocks hepatocyte triglyceride accumulation, offering druggable access to the genetically validated but intractable mARC1 axis.

## Introduction

Obesity and associated metabolic syndromes, arising from chronic consumption of high sugar/high fat Western diets (WD), have steadily risen over the past 50 years. In particular, combined with a sedentary lifestyle, this has led to a significant rise in obesity-related metabolic dysfunction-associated steatotic liver disease (MASLD) and its advanced form, metabolic dysfunction-associated steatohepatitis (MASH) (Chew et al., 2023; Doycheva et al., 2017; Huang et al., 2020; Younossi et al., 2018). Collectively, MASLD and MASH are leading causes of liver-related morbidity and mortality. Evidence has further shown MASLD, along with its progressive form MASH, are leading causes of therapy-resistant hepatocellular carcinoma (HCC) globally (Huang et al., 2020; Llovet et al., 2023; Loomba et al., 2021; Wang et al., 2024). Approximately one-third of the global population is now estimated to suffer from WD-induced hepatic steatosis, and in the absence of effective interventions, as many as 2-5% of these individuals are projected to develop HCC (Huang et al., 2020; Llovet et al., 2023; Younossi et al., 2018). Until recently, management during early stages of MASLD primarily relied on lifestyle interventions such as diet and exercise. However, adherence to these interventions remains a significant challenge, underscoring the urgent need for novel therapeutic approaches (Hallsworth and Adams, 2019). Resmetirom, a THR-β agonist, became the first FDA-approved treatment for MASLD/MASH; however, its efficacy is subpar, and toxicities remain to be seen (Harrison et al., 2024). Despite advances in understanding the underlying molecular mechanisms, there are currently no other FDA-approved pharmacological therapies for late-stage MASLD and MASH. In the absence of effective therapies, a significant fraction of MASLD/MASH patients are expected to progress to metastatic and treatment-resistant HCC. Therefore, new therapeutic interventions to reverse MASLD and/or impede progression to HCC are highly sought after.

Glycation is a non-enzymatic reaction in which reactive carbonyl metabolites, the glycolytic by-product methylglyoxal (MGO) being the most abundant and reactive, covalently modify arginine and lysine residues on proteins (Di Sanzo et al., 2021; McEwen et al., 2021; Rabbani et al., 2016). Initially thought to be a passive marker of hyperglycemia that merely reflected stress and aging, emerging evidence highlights glycation as a selective and biologically relevant process, rather than a random stochastic modification (Martin et al., 2025; Trujillo and Galligan, 2023). Importantly, recent studies show that glycation preferentially targets proteins central to key cellular functions, including growth, metabolism, translational regulation, immune responses, and histone dynamics -particularly in response to nutrient availability and metabolic flux; notable examples of MGO-glycated proteins include histones, KEAP1, HSP90, NLRP3, and BRCA2 (Bollong et al., 2018; Galligan et al., 2018; Kong et al., 2024; Nokin et al., 2016; Stanton et al., 2024; Zheng et al., 2019). Additionally, we recently established that DJ-1 protects a functionally coherent set of lipid transport proteins that include FATP2, FABP1, and FABP5 from MGO-driven glycation and degradation (Ciobu et al., 2026). These modifications disrupt molecular stability and protein function by generating advanced glycation end-products (AGEs), which are in turn responsible for a variety of health issues ranging from pancreatic beta-cell dysfunction to neurodegenerative diseases (Chaudhuri et al., 2018; Sun et al., 2019; Yan et al., 2008). To defend against MGO-induced dicarbonyl stress, cells employ two distinct enzymatic systems. The canonical glyoxalase system, comprising GLO1 (lactoylglutathione lyase) and GLO2 (hydroxyacylglutathione hydrolase), utilizes glutathione as a cofactor to catalyze the conversion of MGO to non-toxic D-lactate (Rabbani and Thornalley, 2012). A second, non-canonical defense is provided by DJ-1 (PARK7), a Parkinson’s disease-associated protein originally characterized as a deglycase (Richarme et al., 2017; Richarme et al., 2015) and more recently also shown to function as a glyoxalase that antagonizes MGO-driven protein glycation in a context-dependent manner (Coukos et al., 2023; Gao et al., 2023). Whether DJ-1 functions primarily as a deglycase or a glyoxalase may ultimately depend on cellular glutathione availability (Zhou et al., 2022). Although both systems are broadly expressed, their detoxification activity and protein substrate specificity are governed by tissue context, subcellular localization, and the availability of glutathione -factors that are fundamentally altered in the metabolically dysregulated microenvironments. Regardless, if not reversed early, MGO adducts can undergo progressive chemical rearrangements to form a heterogeneous group of irreversible advanced glycation end products (AGEs) (Rabbani et al., 2016). The most common amongst them are methylglyoxal-derived hydroimidazolone (MG-H1) and carboxyethyl arginine (CEA), both referring to MGO-arginine adducts and carboxymethyl lysine (CML) formed by glyoxal lysine reaction (Di Sanzo et al., 2021; Rabbani et al., 2016). Importantly, glycation levels are directly proportional to glucose availability, making it an important pathological mechanism in metabolic disorders that are subjected to constant hyperglycemia. Previous studies have shown that GLO1 expression is diminished in MASLD through both epigenetic and post-translational mechanisms, and that *Glo1* deficiency promotes hepatic steatosis and liver dysfunction (Peter et al., 2024; Spanos et al., 2018). By contrast, the role of DJ-1 in metabolic disease, especially MASLD, remains conflicted and underexplored.

The mitochondrial amidoxime-reducing component (mARC) is a molybdenum-containing reductase that targets N-hydroxylated functional groups (Havemeyer et al., 2006; Wahl et al., 2010). The terminal reductase mARC1, encoded by *MTARC1*, functionally coupled with cytochrome b5 (CYB5B) and cytochrome b5 reductase (CYB5R3) in a three-component electron-transfer system that localizes to the outer mitochondrial membrane and relays electrons from NADH to mARC1 (NADH → CYB5R3 → CYB5B → mARC1) to provide reducing power (Struwe et al., 2023). Beyond its well-characterized reduction of xenobiotic N-hydroxylated compounds, such as amidoxime prodrugs and other N-oxygenated drugs, mARC system reduces endogenous substrates such as N-hydroxy-L-arginine (NOHA) to L-arginine and nitrite to nitric oxide under hypoxia (Maia and Moura, 2015; Struwe et al., 2023). However, its physiological substrate repertoire remains incompletely defined. Notably, a common missense variant in *MTARC1* (p.Ala165Thr; rs2642438) is associated with protection from steatosis, MASH, cirrhosis, and liver-related mortality, establishing the mARC1 system as a genetically validated determinant of MASLD (Emdin et al., 2020; Luukkonen et al., 2020). While p.A165T (rs2642438) is the major and most common protective variant, several rarer *MTARC1* alleles phenocopy its liver-protective effects, including the low-frequency missense variant p.M187K and the protein-truncating loss-of-function variants p.R200Ter and p.R305Ter (Arriaga-Gonzalez et al., 2026; Ciociola et al., 2025; Emdin et al., 2020). Corresponding murine studies have shown that the mARC1A165T variant is unstable and functionally impaired in its interaction with the CYB5B/CYB5R3 electron-transfer partners and, in agreement with the human phenotype, protects animals against diet-induced MASLD — a phenotype fully recapitulated by genetic loss of *MTARC1* (Ben Saad et al., 2026; Luukkonen et al., 2020; Tie et al., 2026; Yin et al., 2026). Importantly, loss of *Mtarc1* and not its paralog *Mtarc2* recapitulates this protection and markedly reduces hepatic triglyceride (TG) accumulation (Lewis et al., 2023). *Mtarc1* loss further upregulates biosynthetic enzymes CEPT1 and PEMT, which remodel lipid-droplet phospholipid composition to reduce droplet size and accelerate turnover (Tie et al., 2026). Although the *MTARC1* minor allele and other rare loss-of-function events are established genetic predictors of protection from MASLD, the mechanistic basis of this protection remains undefined, and several key questions are unresolved. Whether these effects reflect a direct effect of mARC1 in lipid handling or a downstream consequence of reduced steatosis remains to be established. Moreover, whether other components of the electron transfer chain, CYB5R3 and CYB5B, have a similar role in MASLD is not known.

Here we show that DJ-1 protects CYB5B from methylglyoxal glycation at specific arginine residues within its heme-binding domain, thereby sustaining hepatic triglyceride accumulation during overnutrition. Counterintuitively, DJ-1 deficiency therefore protects against MASLD: loss of DJ-1 permits CYB5B glycation, impairs its function, and lowers hepatic triglyceride burden—a phenotype recapitulated by hepatic *Cyb5b* deficiency. Pharmacological DJ-1 inhibition reproduces this effect, reducing lipid and triglyceride accumulation in primary hepatocytes and establishing the DJ-1–CYB5B axis as a tractable therapeutic target in MASLD.

## Results

### Loss of DJ-1 protects against Western diet–induced weight gain and adiposity

DJ-1 is known to mitigate MGO-driven glycation by acting as a lysine/arginine-specific deglycase or MGO-targeting glyoxalase in a context-dependent manner (Coukos et al., 2023; Gao et al., 2023; Richarme et al., 2017; Richarme et al., 2015; Zhou et al., 2022). MGO levels are elevated in obesity and diabetes in both mouse models and humans, and higher levels correlate with worse disease (Akinrimisi et al., 2025; Matafome et al., 2013; Scheijen and Schalkwijk, 2014). Consistent with a pathogenic role, glyoxalase 1, the major MGO-detoxifying glyoxalase system, is repressed in hypertrophic adipocytes, and its overexpression protects mice from diet-induced obesity and related metabolic syndromes (Brouwers et al., 2011; Rabbani and Thornalley, 2019). These observations predict that impairing MGO clearance should exacerbate obesity. In stark contrast, when we challenged *Dj-1* knockout (KO) animals to an obesogenic WD *ad libitum* (60% kcal from fat) with high-fructose/high-glucose water (23.1 g/L D-fructose, 18.9 g/L D-glucose), we observed the opposite effect. As expected, *Dj-1* wild-type (WT) animals steadily gained significant weight over that period and exhibited typical adipocyte hypertrophy, high fat mass, hypercholesterolemia, deregulated adiposity-linked adipokines, such as leptin and IGFBP-1, and impaired glucose tolerance **(Fig. 1a-c, Suppl. Fig. 1a-f)**. Unlike GLO1, hypertrophic adipocytes maintained DJ-1 expression (Rabbani and Thornalley, 2019) **(Suppl. Fig. 1g)**. Furthermore, wild-type WD-fed mice developed hepatomegaly, hepatic steatosis and neutral lipid accumulation, pro-inflammatory immune infiltration, and liver damage (elevated serum alanine transaminase (ALT)) **(Fig. 1d-f, Suppl. Fig. 2a-e)**. Importantly, these obesogenic, diabetogenic, steatogenic, and carcinogenic effects were all significantly attenuated in *Dj-1-*deficient male and female animals across all measured parameters **(Fig. 1a-f, Suppl. Figs. 1, 2)**. Moreover, this protection persisted even under a less obesogenic 42% high-fat WD with a significantly different formulation **(Suppl. Table 1) (Fig. 1g; Suppl. Fig. 2f, g)**. Metabolic cage analysis revealed comparable food and water intake between genotypes **(Suppl. Fig. 3a–d)**, excluding reduced consumption as the basis for the lower weight gain in *Dj-1*⁻^/^⁻ mice. WD-fed *Dj-1*⁻^/^⁻ mice did not exhibit the increased oxygen consumption, CO₂ production, or energy expenditure seen in WD-fed *Dj-1*-proficient littermates, instead resembling SD-fed animals **(Suppl. Fig. 3e–g)**, and showed no UCP-1 induction **(Suppl. Fig. 3h)**—arguing against enhanced fatty-acid oxidation or thermogenesis as the mechanism of protection. We reason that this divergence from *Glo1* deficient mice reflects a fundamental difference in how the two enzymes act: whereas GLO1/2 functions as a bulk cytosolic scavenger of MGO, DJ-1 can exert its MASLD-relevant effect through targeted deglycation of specific protein clients, such that its loss selectively impairs the function of these clients rather than broadly elevating glycative stress. To that end, we have recently shown that several lipid handling proteins, including FATP2, FABP1, and FABP5, are targeted by MGO, and further showed R12, R23, and R129 of FABP5 as particularly sensitive to MGO adduction (Ciobu et al., 2026). In line with this, WD-fed Dj-1-deficient mice showed significantly lower enterocyte fatty acid uptake than WT littermates, without a difference in total intestine length, and conversely exhibited significantly increased fecal lipid excretion, indicating reduced lipid assimilation **(Fig. 1h; Suppl. Fig. 3i, j)**.

**Figure 1.**
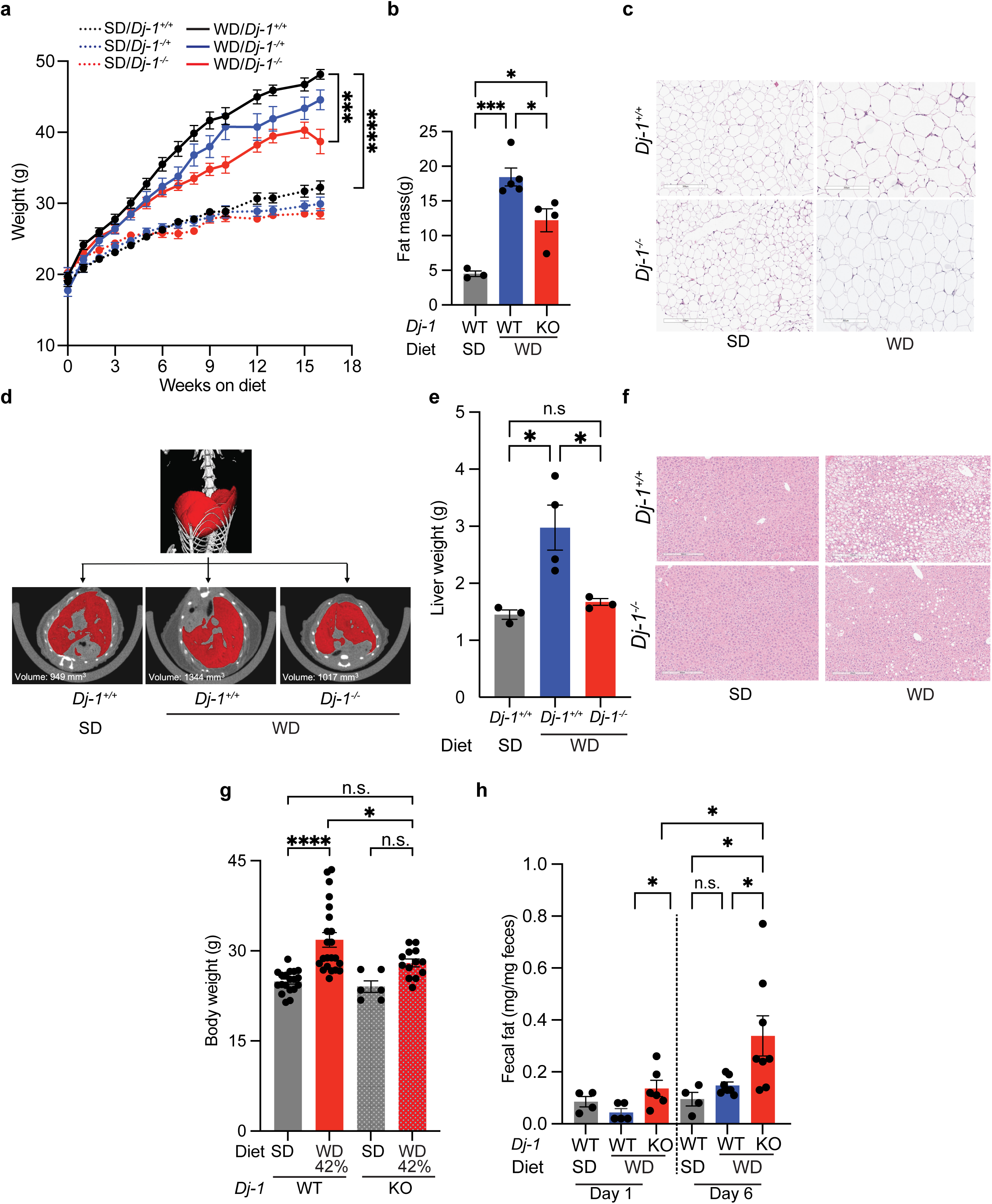
*Dj-1* deficiency attenuates diet-induced obesity and adiposity. **(a)** Body weights of male *Dj-1^+/+^*, *Dj-1^+/−^*, and *Dj-1^−/−^* mice maintained on SD or WD *ad libitum* (*Dj-1^+/+^* SD: n = 11; *Dj-1^+/+^* WD: n = 16; *Dj-1^+/−^* SD: n = 7; *Dj-1^+/−^* WD: n = 12; *Dj-1^−/−^* SD: n = 3; *Dj-1^−/−^* WD: n = 16); **(b)** Fat mass (by MRI) after 18 weeks of indicated dietary challenge (*Dj-1^+/+^* SD: n = 3; *Dj-1^+/+^* WD: n = 5; *Dj-1^−/−^* WD: n = 4); **(c)** Representative H&E-stained epididymal white adipose tissue from *Dj-1^+/+^* and *Dj-1^−/−^* mice fed SD or WD *ad libitum* for 18 weeks; **(d)** Representative contrast-enhanced μCT images of livers in SD- or WD-fed mice with indicated *Dj-1* genotype; **(e)** Liver weights in SD-fed *Dj-1^+/+^* mice (n = 3), WD-fed *Dj-1^+/+^* mice (n = 4), and WD-fed *Dj-1^−/−^* mice (n = 3); **(f)** Representative H&E-stained liver sections from *Dj-1*-proficient or -deficient animals fed indicated diets; **(g)** Body weights of WT and *Dj-1* KO mice fed SD or 42% high fat WD (*ad libitum*, 10 weeks) (WT SD: n = 19; WT WD: n = 22; KO SD: n = 6; KO WD: n = 13); **(h)** Fecal fat content in male WT and *Dj-1* KO mice fed SD or WD *ad libitum* (n ≥ 4). Data are presented as mean ± SEM. n.s: not significant; *P < 0.05, **P < 0.01, ***P < 0.001, ****P < 0.0001.

Collectively, these findings establish DJ-1 as a critical driver of obesity and associated metabolic disorders, acting at least in part by promoting dietary lipid absorption and hepatic lipid accumulation.

### Hepatic *Dj-1* deficiency protects against diet-induced liver steatosis and progression

Our data thus far indicate a profound systemic effect of germline *Dj-1* deficiency on obesity and metabolic dysfunction. However, these hepatoprotective effects could reflect reduced weight gain and systemic metabolic improvement rather than a cell-autonomous function of DJ-1 in hepatocytes. We therefore asked whether DJ-1 is required cell-autonomously for WD-induced hepatic steatosis. We first assessed DJ-1 expression in WD-induced steatotic livers and found to be elevated relative to SD-fed controls **(Fig. 2a)**. To directly address its role, we pre-conditioned *Dj-1-*sufficient animals with WD for approximately ∼12 weeks to initiate liver steatosis, followed by administration of adeno-associated virus 8 (AAV8) encoding GFP linked to either non-targeting control or *Dj-1*-targeting shRNA **(Fig. 2b)**. We maintained the animals on the same WD *ad libitum* for an additional 12 weeks and harvested livers for *ex vivo* analyses. Importantly, there was no difference in WD-induced weight gain between mice receiving control or *Dj-1*-targeting shRNAs **(Suppl. Fig. 4a, b)**. Despite this indifference, *ex vivo* analysis of livers showed that *Dj-1* knockdown protected livers from steatosis and excessive liver damage. Briefly, *Dj-1* depleted livers retained their characteristic reddish coloration while those with control shRNA were discolored and appeared pale pink, indicative of lipid and TG accumulation **(Fig. 2b)**. Importantly, mice with adipose tissue directed *Dj-1* knockdown were not protected from WD-induced steatotic liver damage **(Fig. 2b; Suppl. Fig. 4b)**. This is further evident from liver histology that showed substantial lipid droplet buildup in livers supplied with control shRNA relative to those receiving *Dj-1*-targeting shRNA **(Fig. 2c)**. Moreover, in striking contrast to WD-fed *Dj-1*-sufficient animals, WD-fed *Dj-1*-deficient counterparts maintained hepatic integrity and metabolic homeostasis, as evidenced by basal serum TG, cholesterol, and ALT levels comparable to those of SD-fed wildtype controls **(Fig. 2d; Suppl. Fig. 4c, d)**.

**Figure 2.**
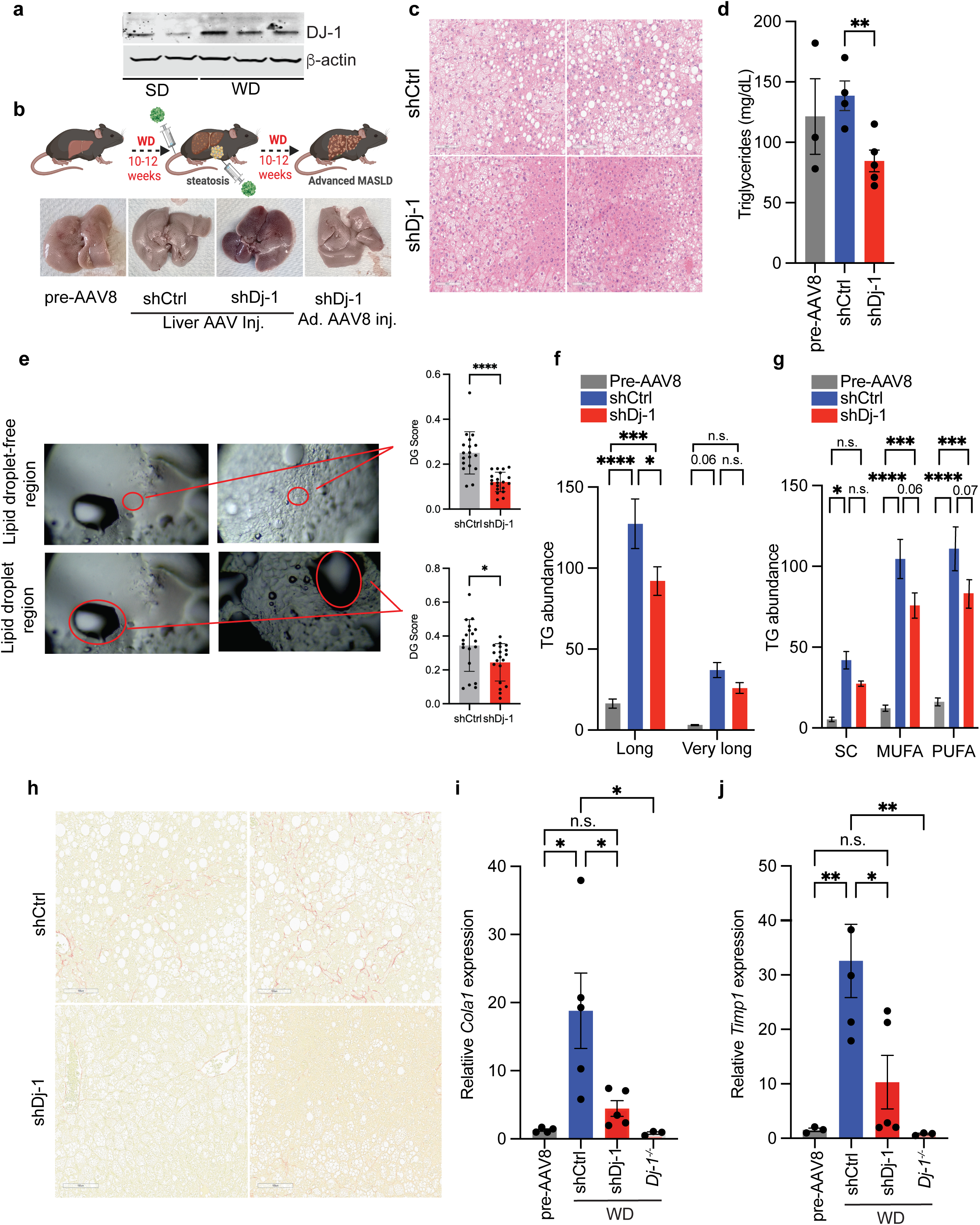
Hepatocyte-specific *Dj-1* depletion suppresses hepatic triglyceride accumulation and fibrosis. **(a)** Hepatic DJ-1 protein levels in SD- and WD-fed mice; **(b)** Experimental outline of AAV8-mediated hepatic *Dj-1* knockdown and representative livers from WD-fed animals administered with indicated AAV8; **(c)** Representative H&E-stained liver sections from WD-fed mice administered AAV8-encoded shCtrl or shDj-1; **(d)** Plasma triglyceride levels in WD-fed mice before and after administration of AAV8-encoded shCtrl or shDj-1 (pre-AAV8: n = 3; shCtrl: n = 4; shDj-1: n = 5); **(e)** Representative Raman spectroscopy images and quantification of triglyceride-associated signal in lipid droplet-free and lipid droplet-containing regions of liver sections from shCtrl and shDj-1 mice (n = 4); **(f & g)** Abundance of hepatic TG stratified by chain length (f) or desaturation (g) in livers of WD fed mice before (n = 2) or after administration with AAV8-encoded shCtrl or shDj-1 (n = 3); **(h)** Representative Sirius Red-stained liver sections from WD-fed mice receiving indicated AAV8-shRNAs; **(i–j)** Relative expression of the fibrosis-associated genes *Col1a1* **(i)** and *Timp1* **(j)** in livers of WD-fed mice, as indicated n ≥ 3). Data are presented as mean ± SEM. Statistical significance: n.s., not significant; *P < 0.05, **P < 0.01, ***P < 0.001, ****P < 0.0001.

To determine whether reduced lipid droplets reflect a genuine decrease in hepatic TG content, we quantified TG directly using Raman spectroscopy, which detects biological molecules based on their characteristic vibrational frequencies (Sheikh et al., 2024). We measured TG-specific Raman spectra in both lipid droplets and droplet-free regions of WD-fed livers with and without *Dj-1* silencing (≥3 areas per mouse; n = 4 animals per shRNA). TG content was significantly reduced in *Dj-1*-silenced livers in both compartments, indicating that the decrease reflects altered hepatic lipid content rather than a change in droplet size or number **(Fig. 2e; Suppl. Fig. 4e, f)**.

Next, we performed targeted lipidomics on murine livers from the mice described in Figure 2b, comparing total lipid and phospholipid content, acyl-chain saturation, and acyl-chain length across early (pre-AAV8) and advanced steatosis in *Dj-1*-proficient versus -deficient conditions. Principal component analysis clearly separated early from advanced steatotic profiles but revealed minimal divergence between *Dj-1*-proficient and -deficient livers **(Suppl. Fig. 5a)**. With progression from early to advanced steatosis, *Dj-1*-proficient livers showed the expected accumulation of cholesterol esters (CE) and TG, together with broad and TG-specific increases in both saturated and unsaturated acyl species—most pronounced for those bearing one to four double bonds— and in both long-chain (13–21 carbon) and very-long-chain (≥22 carbon) acyl chains **(Fig. 2f, g; Suppl. Fig. 5b-e; Suppl. Table 2)**. By contrast, at the advanced stage the only major difference between *Dj-1*-proficient (shCtrl) and -deficient (shDj-1) livers was a reduction in TG content in the *Dj-1*-deficient livers **(Suppl. Fig. 5d)**. This decrease arose predominantly from monounsaturated fatty acids (MUFA)- and polyunsaturated fatty acids (PUFA)-containing TG species and was most pronounced for long-chain acyl species (13–21 carbon), with very-long-chain species (≥22 carbon) showing a similar but modest trend **(Fig. 2f, g)**.

Since fibrosis arises as a direct consequence of chronic steatosis, we next assessed fibrosis in these WD-fed animals. Sirius Red staining confirmed early fibrosis in WD-fed *Dj-1*-proficient livers, which was entirely absent in *Dj-1*-deficient livers **(Fig. 2h)**. Consistent with this, WD feeding significantly induced expression of key pro-fibrotic genes including *Col1a1* and *Timp1* in WD-fed *Dj-1*-proficient livers relative to pre-AAV8 baseline, an increase that was completely abrogated in both *Dj-1*-silenced and -deficient livers **(Fig. 2i, j)**. Quantitative mRNA analysis further ruled out transcriptional alterations in genes involved in lipid import and trafficking proteins (*Cd36*, *Fabp1*), fatty acid oxidation (*Cpt1*), de novo lipogenesis (*Fasn*, *Srebp1*), or lipolysis (*Ppara*) **(Suppl. Fig. 4g)**. Collectively, these data highlight the cell-autonomous role of DJ-1 in promoting liver steatosis and its progression via triglyceride modulation.

### DJ-1-sensitive CYB5B glycation impairs hepatic steatosis

Given the role of DJ-1 in mitigating glycative stress, we next examined whether its loss altered cellular MGO levels or glycation-adduct abundance. Notably, WD-fed *Dj-1*-silenced livers did not show a broad increase in MGO but exhibited a modest expansion of the MG-H1-modified proteome, with no corresponding changes in other AGEs and no broad alterations in serum AGEs—indicating a glyoxalase-independent likely, hepatocyte-specific, localized effect **(Suppl. Fig. 6a-d)**. This pattern was recapitulated *in vitro*: *DJ-1* knockdown in HepG2 cells produced only a modest increase in MG-H1 adducts, whereas exogenous MGO treatment (3mM, 5 hours) caused a much broader expansion of the MG-H1-modified proteome **(Suppl. Fig. 6e)**. Together, these findings indicate that DJ-1 does not act through broad changes in MGO or global protein glycation, but rather through effects on specific MGO targets. Consistent with this, our recent chemoproteomic survey identified a small subset of hepatocyte proteins as MGO targets, enriched for proteins involved in lipid metabolism (Ciobu et al., 2026). DJ-1 loss reduced the abundance of these targets and decreased uptake of exogenous lipids (50μM, 30 mins) **(Suppl. Fig. 6f, g)**. Among the most prominent hits, however, was CYB5B — the electron donor for mARC1, encoded by *MTARC1*, a known genetic determinant of human MASLD — prompting us to ask whether it also contributes to the metabolic consequences of DJ-1 loss **(Fig. 3a)**. First, we confirmed MGO-driven CYB5B glycation *in vitro*. Recombinant CYB5B was incubated with MGO (1 mM, 2 hours) and analyzed by immunoblotting for MGO adducts, as previously described **(Fig. 3b)** (Zheng et al., 2019). This revealed robust CYB5B glycation accompanied by a modest upward mobility shift on SDS-PAGE **(Fig. 3b)**. This shift most likely reflects anomalous electrophoretic migration that is observed for charge-altering post-translational modifications. Mass spectrometric analysis of glycated CYB5B identified exactly two modified arginine residues—R35, the most susceptible, followed by R28—both located within the heme-binding region of CYB5B **(Fig. 3c; Suppl. Fig. 7)**. Both residues carried the MG-H1 adduct exclusively; we did not detect the alternative MGO-derived AGE, carboxyethyl-arginine (CEA) or CEL. Solvent accessibility shows both residues to be partially exposed **(Suppl. Fig. 6h, i)**. Notably, R54 and R88 are relatively more exposed; however, we do not find any evidence of MGO adductions at these sites **(Suppl. Fig. 6h, i)**.

**Figure 3.**
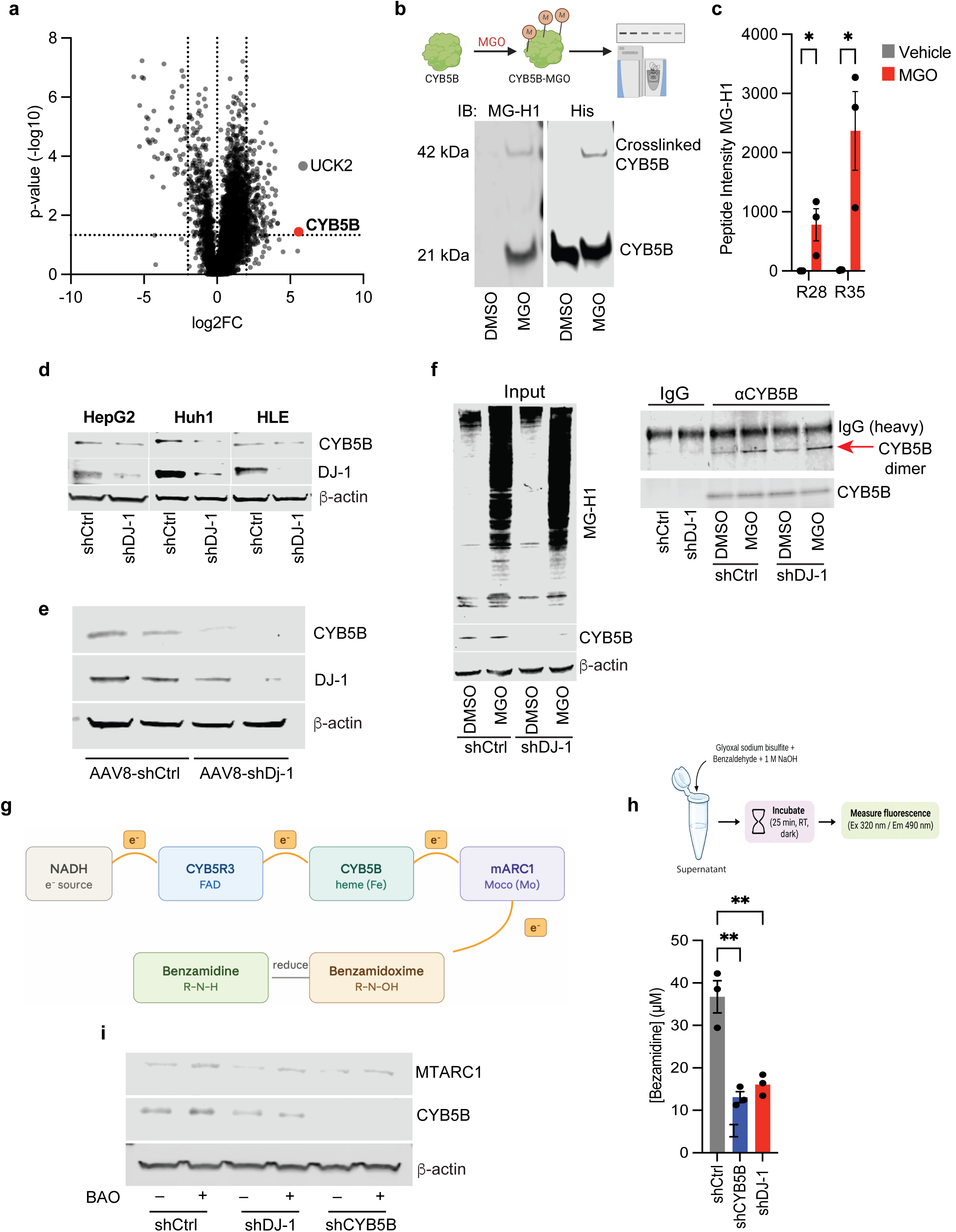
CYB5B is a glycation-sensitive target of DJ-1. **(a)** Volcano plot of published chemoproteomic screen using alk-MGO handle (Ciobu et al., 2026); **(b)** Experimental schematic and representative immunoblots showing MGO-adduction and homodimerization upon *in vitro* glycation of recombinant His-tagged CYB5B (MGO: 1 mM, 2 hours); **(c)** Mass spectrometry-based quantification of MG-H1-modified peptides encompassing CYB5B R28 and R35 residues of CYB5B following MGO treatment (1 mM, 2 hours); **(d & e)** Immunoblot of *DJ-1*-proficient and -silenced hepatic cell lines (d) or livers from WD-fed mice (e) probed with indicated antibodies; **(f)** Immunoblots of input or indicated immunoprecipitates from DJ-1-proficient or -deficient cells treated with DMSO or MGO (3 mM, 5 hours) probed with stated antibodies. Red arrow indicates cross-linked CYB5B; **(g)** Schematic representation of the NADH–CYB5R3–CYB5B–mARC1 electron transfer pathway involved in the reduction of model substrate BAO to benzamidine; **(h)** Schematic of the fluorescence-based benzamidine detection assay (top) and quantification of benzamidine production in the indicated HepG2 cells following BAO treatment (5 mM, 2 h) (bottom); **(i)** Representative immunoblots showing MTARC1, DJ-1, and CYB5B protein levels in shCtrl, shDJ-1, and shCYB5B HepG2 cells in the presence or absence of BAO. Data are presented as mean ± SEM. *P < 0.05.

Next, we asked how DJ-1 loss affects CYB5B levels. We measured CYB5B protein levels in isogenic DJ-1-proficient and -deficient human hepatic cell lines (HepG2, HLE, Huh1) and in livers from WD-fed mice, using two complementary models of *Dj-1* loss: germline *Dj-1* knockout and AAV8-mediated hepatocyte-restricted *Dj-1* silencing in wild-type animals, each with time-matched controls. Across all systems, CYB5B was markedly reduced in DJ-1-deficient cells **(Fig. 3d, e; Suppl. Fig. 8a)**; MGO treatment (3mM, 5 hours) phenocopied this effect **(Suppl. Fig. 8b)**. MGO-driven glycation is known to promote protein cross-linking (Bollong et al., 2018; Martin et al., 2025), providing a potential explanation for the loss of monomeric CYB5B observed here. Consistent with this, *in vitro* glycation of recombinant CYB5B generated a higher-molecular-weight dimer bearing MGO adducts **(Fig. 3b)**. To determine whether this also occurs in cells, we immunoprecipitated CYB5B from *DJ-1*-proficient and -deficient HepG2 cells treated with vehicle or MGO (3mM, 5 hours) and immunoblotted with an αMG-H1 antibody. A band migrating at the expected size of the CYB5B dimer (∼42 kDa) was detected in vehicle-treated *DJ-1*-deficient but not proficient cells as well as MGO-treated *DJ-1*-proficient cells and was expectedly most pronounced in MGO-treated *DJ-1*-deficient cells **(Fig. 3f)**. Overall, these data establish CYB5B is a DJ-1 sensitive target of MGO and show that glycation at R28 and R35, within the heme-binding region, promotes cross-linking at the expense of the functional monomer.

CYB5B is an outer mitochondrial membrane cytochrome b5 that serves as the obligate electron-transfer partner of the mARC1, relaying electrons from CYB5R3 to mARC1 to support their N-reductive activity **(Fig. 3g)** (Plitzko et al., 2013) . Therefore, we asked whether loss of DJ-1 impairs mARC1 activity by measuring the conversion of model substrate benzamidoxime (BAO) to benzamidine (Havemeyer et al., 2006). Isogenic *CYB5B*- or *DJ-1*-proficient and -deficient HepG2 cells were incubated with BAO (5 mM), and its mARC1-reduced product, benzamidine, was fluorescently quantified in the supernatant, as before (Jakobs et al., 2014; Ortiz-Hernandez et al., 2019). While wildtype HepG2 cells efficiently reduced BAO to benzamidine in a CYB5B-dependent manner; this reaction was significantly impaired in *DJ-1*-deficient cells **(Fig. 3h; Suppl. Fig. 8c**). Importantly, BAO incubation elevated mARC1 and CYB5B protein levels in control HepG2 cells; however, this increase was blunted in *DJ-1*-deficient cells **(Fig. 3i)**. Notably, BAO-driven mARC1 induction was restrained by *CYB5B* loss **(Fig. 3i)**. Collectively, these data highlight the functional link between N-hydroxyl stress and DJ-1-dependent CYB5B induction.

*CYB5B* expression is higher in advanced MASH clinical samples (Li et al., 2025) and CYB5B and MTARC1 protein abundance is increased in WD-induced steatotic livers of our mouse model **(Suppl. Fig. 8d-f)**. Interestingly, this increase is attenuated in livers harvested from WD-fed *Dj-1*-deficient animals (**Suppl. Fig. 8a**). Previous studies with *MTARC1* loss-of-function alleles show that protection from MASLD is largely driven by defective lipid metabolism and TG accumulation (Ben Saad et al., 2026; Lewis et al., 2023; Tie et al., 2026; Yin et al., 2026) – a phenotype fully recapitulated by *Dj-1* loss **(Fig. 2)**. However, whether DJ-1 loss confers this protection through CYB5B remains unknown. To address this, we employed an *in vitro* model of hepatocellular steatosis. Incubation with a BSA-conjugated oleate: palmitate mixture (2:1; 500 µM; 48 hours) induced robust lipid accumulation in control HepG2 cells, and this response was significantly attenuated in *DJ-1*- and *CYB5B*-deficient cells **(Fig. 4a; Suppl. Fig. 8g)**. Because DJ-1 functions as a protein deglycase, we reasoned that it may preserve CYB5B function by preventing glycation at R28 and R35. We therefore asked whether wild-type or glycation-mimetic (R28Q/R35Q) CYB5B could restore lipid accumulation in *DJ-1*-deficient cells. Wild-type CYB5B modestly reduced lipid accumulation whereas glycation-mimetic mutant had no effect, indicating glycation at this site is functionally deleterious **(Fig. 4b; Suppl. Fig. 8h)**. The partial rescue by ectopic CYB5B is likely due to continued glycation of ectopic CYB5B and modification of CYB5B-independent targets such as FABP1 and FABP5 (Ciobu et al., 2026).

**Figure 4.**
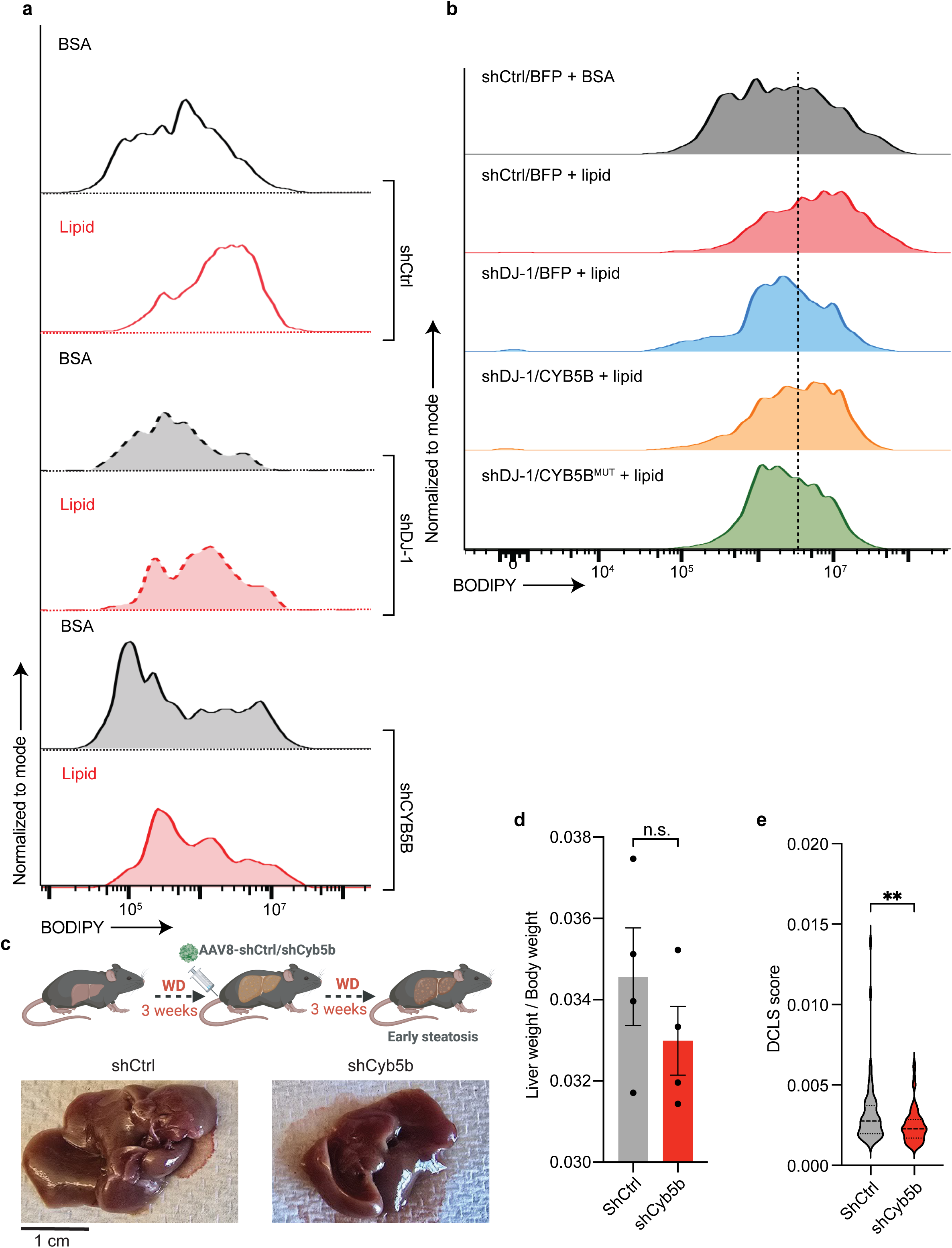
CYB5B depletion reduces lipid accumulation and attenuates hepatic steatosis. **(a)** Representative histograms of BODIPY fluorescence in HepG2 cells transduced with indicated shRNAs and treated with BSA or a mixture of oleate (OA) and palmitate(PA) (2:1 molar ratio, 500 µM, 48 hours); **(b)** BODIPY fluorescence intensity in indicated HepG2 cells expressing stated CYB5B variant or not; **(c)** Top: Experimental schematic of investigating liver-specific role of CYB5B in liver steatosis *in vivo*; Bottom: Representative *ex vivo* livers from WD-fed mice (∼6 weeks *ad libitum*) administered AAV8-encoded shCtrl or shCyb5b; **(d)** Normalized liver weights from indicated WD-fed mice (n = 4); **(e)** Raman spectroscopy-based assessment of hepatic TG content from indicated WD-fed animals ( n = 3). Data are presented as mean ± SEM. n.s., not significant; **P < 0.01.

Next, we asked whether hepatic *Cyb5b* loss phenocopies hepatoprotective effects of *Dj-1* deficiency. To address this, we pre-conditioned wild-type C57BL/6 mice by WD feeding *ad libitum* for 3 weeks followed by liver-targeted *Cyb5b* knockdown via AAV8-encoded shRNA (**Fig. 4d**). We harvested time-matched livers following 3 weeks of additional dietary challenge. Although this represents an early time point, control but not *Cyb5b*-deficient livers show signs of hepatomegaly (**Fig. 4d, e**). In line with *in vitro* observation **(Fig. 3h)**, hepatic *Cyb5b* loss also concurrently decreased MTARC1 expression *in vivo* **(Suppl. Fig. 8i)**. Consistently, hepatic triglyceride accumulation measured by Raman spectroscopy was significantly reduced upon *Cyb5b* knockdown **(Fig. 4e)**. Therefore, DJ-1-CYB5B regulatory axis is a major determinant of liver steatosis and dysfunction.

### Pharmacological targeting of DJ-1 suppresses lipid accumulation

Given our murine data on DJ-1 requirement in MASLD pathobiology, we next investigated its expression in human disease. Corroborating our experimental findings, hepatic *DJ-1* expression is elevated in advanced MASLD/MASH across multiple independent human transcriptomic datasets, tracking with disease severity by several measures—including MASLD versus MASH status, steatosis grade, and fibrosis stage (Hoang et al., 2019; Kendall et al., 2023; Li et al., 2025; Luo et al., 2024; Suppli et al., 2019; Yao et al., 2022) **(Suppl. Fig. 9a-d)**. Consistent with these transcriptomic findings, immunoblot analysis showed relatively high DJ-1 expression in 50% (6 of 12) MASLD samples, which correlated strongly and significantly with that of FABP1 (r = 0.88, p < 0.0001), a marker of steatosis severity and consistent with DJ-1-dependent stabilization of lipid-handling proteins in human disease (Newberry et al., 2006; Wang et al., 2015) **(Fig. 5a, b)**. We next asked whether pharmacological DJ-1 inhibition could phenocopy genetic *Dj-1* loss. Using the recently characterized covalent DJ-1 inhibitor FM247 (DJ-1i) (Maksimovic et al., 2021), we first confirmed target engagement in liver cells: DJ-1i treatment (5 µM) in HepG2 cells modestly increased MG-H1 and CML/CEL glycation marks on proteins, consistent with on-target DJ-1 inhibition **(Fig. 5c)**. In line with genetic *Dj-1* loss, FM247 reduced steady-state levels of CYB5B and lipid accumulation in a panel of liver lines **(Suppl. Fig. 9e-g)**. Extended incubation of primary hepatocytes with lipids is known to induce steatotic TG accumulation (Gomez-Lechon et al., 2007). Importantly, FM247 lowered CYB5B protein levels and prevented FABP1 induction, with a corresponding block in neutral lipid accumulation **(Fig. 5d-f)**, establishing pharmacological tractability of the DJ-1/lipid uptake axis in a physiologically relevant cellular context.

**Figure 5.**
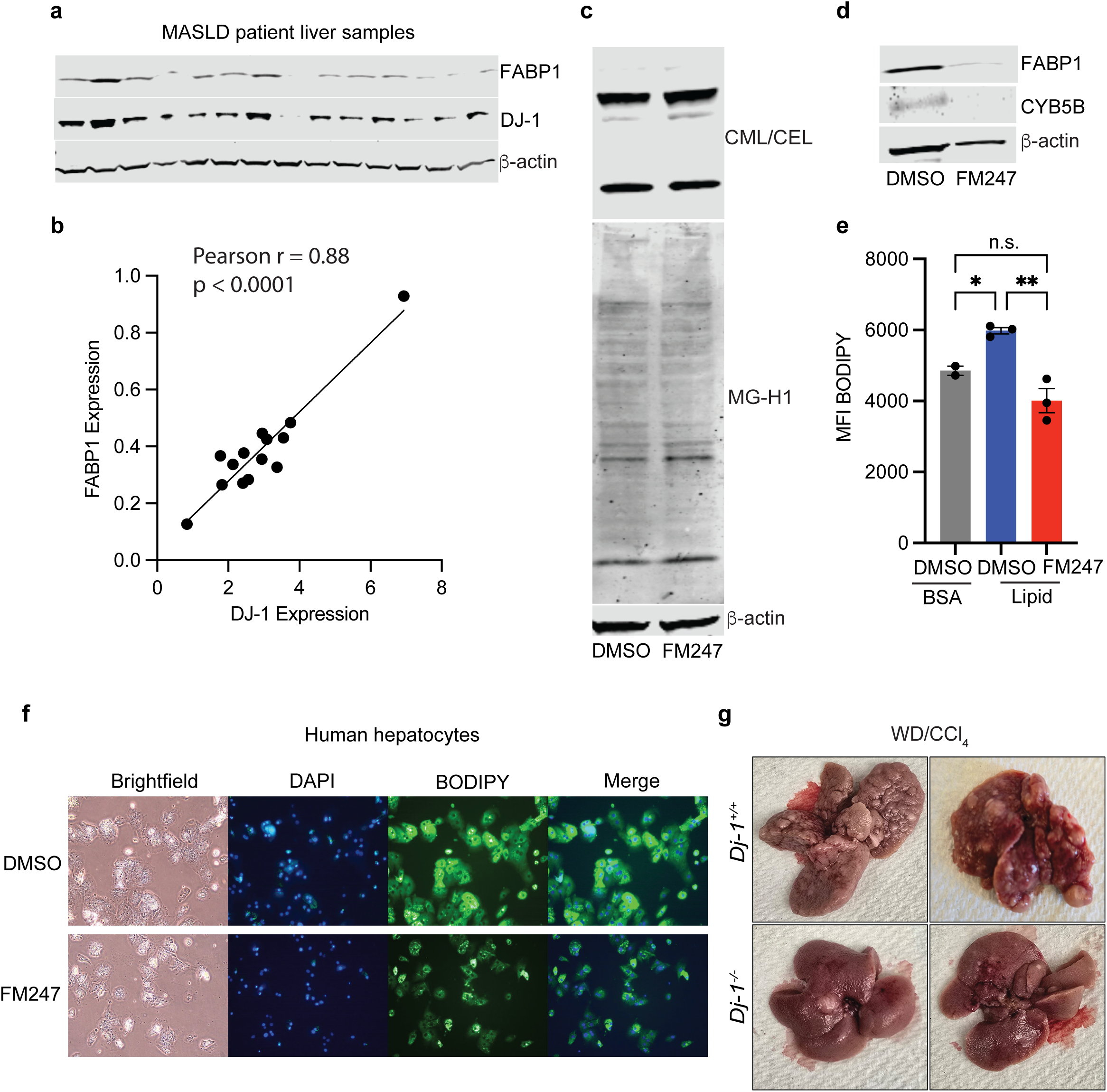
Pharmacological DJ-1 inhibition reduces lipid accumulation. **(a)** Immunoblot showing DJ-1 and FABP1 protein levels in human MASLD liver samples (n = 14); **(b)** Pearson correlation analysis of DJ-1 and FABP1 protein expression in human MASLD liver samples from 5a; **(c)** Immunoblot showing CML/CEL and MG-H1 glycation adducts in HepG2 cells following treatment with DMSO or the DJ-1 inhibitor FM247 (5μM, 24h); **(d)** FABP1 and CYB5B protein levels in primary human hepatocytes following DMSO or FM247 treatment (5μM, 24h); **(e)** Flow cytometric quantification of intracellular neutral lipid accumulation (BODIPY MFI) in primary human hepatocytes treated with BSA or lipid mix OA/PA/LA (50 µM each, 24 h) in the presence of DMSO or FM247 (5μM, 24h) (DMSO/BSA: n = 2; DMSO/lipids: n = 3; FM247/lipids: n = 3); **(f)** Representative images of samples from 5e; **(g)** Livers from *Dj-1^+/+^* and *Dj-1^−/−^* mice subjected to WD/CCl₄-induced liver injury and tumorigenesis. Data are presented as mean ± SEM. n.s., not significant; *P < 0.05, **P < 0.01.

Hepatocarcinogenesis is a major consequence of MASLD progression (Llovet et al., 2023; Loomba et al., 2021). We have recently shown that DJ-1 is dispensable in genetic models that bypass steatosis, raising the question of whether it becomes necessary when tumors arise through steatosis itself. We therefore turned to the WD/CCl₄ model, in which liver cancer develops through steatosis and fibrosis and so recapitulates the sequence seen in human disease (Tsuchida et al., 2018). Steatosis was first established by *ad libitum* Western diet feeding (∼18 weeks), followed by low-dose CCl₄ (0.32 mg/kg). Strikingly, *Dj-1*-deficient mice developed significantly fewer and smaller tumors than *Dj-1*-proficient controls **(Fig. 5g)**.

Collectively, these findings establish DJ-1 as a driver of MASLD progression that acts through glycation-dependent regulation of CYB5B—offering a feasible, actionable alternative to the clinically validated but undruggable determinant mARC1, and positioning DJ-1 as a protein-level sensor that couples nutrient stress to steatotic liver disease.

## DISCUSSION

Dicarbonyl stress has long been regarded as a nonspecific consequence of metabolic dysfunction rather than a regulated modification with defined protein targets. Recent chemoproteomics and mass spectrometry advances have fundamentally revised our understanding of protein glycation (Zheng et al., 2020b). Far from being a passive marker of hyperglycemia or indiscriminate proteome damage, glycation selectively modifies a discrete set of proteins central to cellular metabolism, redox homeostasis, and genome integrity — among them histones, KEAP1, HSP90, BRCA2, FABP5, and, as we show here, CYB5B (Bollong et al., 2018; Ciobu et al., 2026; Galligan et al., 2018; Kong et al., 2024; Nokin et al., 2016; Wang et al., 2026; Zheng et al., 2019). Our study reveals the physiological consequence of this regulation in metabolic dysregulation: in the absence of DJ-1, glycation-dependent impairment of systemic and hepatic lipid metabolism renders mice resistant to diet-induced obesity, steatohepatitis, and MASLD-driven hepatocarcinogenesis.

Global *Dj-1* loss has been shown to protect animals from diet-induced obesity with resistance attributed to enhanced fatty acid β-oxidation, increased thermogenesis, and adipose tissue browning (Shi et al., 2015; Wu et al., 2017; Xu et al., 2018). Our findings confirm this protection — *Dj-1* loss reduced adiposity, hepatic steatosis, and glucose intolerance on Western diets containing either 60% or 42% kcal from fat with added fructose and glucose — but point to a different underlying mechanism. Rather than increased energy expenditure, we find that *Dj-1*-deficient animals are impaired in assimilating dietary fat, implicating the input side of energy balance rather than its output. Supporting this, we have recently identified several lipid transport proteins and cytoplasmic chaperones as targets of methylglyoxal that require DJ-1 for restoration; in its absence, these modifications persist, and efficient lipid handling is lost (Ciobu et al., 2026). Importantly, the present and prior studies employed diets differing in fat content, fat source, and the presence of added sugars, which may contribute to the mechanistic discordance despite the consistent phenotype across models underscoring that fat content, source, and accompanying sugars are separable variables.

Our study highlights the complementary roles of the two MGO-neutralizing systems. Glyoxalase 1 is progressively lost as hepatic lipid accumulates — lipid loading drives its hyperacetylation, ubiquitination and degradation, and its activity falls in proportion to liver triglyceride content (Peter et al., 2024; Spanos et al., 2018) — and circulating MGO rises with advancing liver disease (Akinrimisi et al., 2025; Hernandez-Castillo and Shuck, 2021; Matafome et al., 2013; Moraru et al., 2018). Together these observations have been taken to indicate that dicarbonyl stress is uniformly injurious to the liver. Our findings complicate that view: DJ-1, the other arm of the system, is required for steatosis and for hepatocarcinogenesis, such that its loss is protective rather than damaging. The explanation lies in substrate specificity. DJ-1 has been assigned both biochemical activities, glyoxalase and deglycase, and which predominates appears to be context- and glutathione-dependent; in the setting examined here it acts downstream of adduct formation, functioning as a deglycase that removes modifications from a defined set of client proteins (Coukos et al., 2023; Gao et al., 2023; Maksimovic et al., 2021; Richarme et al., 2017; Richarme et al., 2015; Zheng et al., 2019; Zhou et al., 2022). We demonstrate that DJ-1 acts as a protein-selective deglycase on clients including FABP1, FABP5 and CYB5B, each implicated in hepatic lipid handling, so that its loss disables lipid acquisition rather than causing generalized injury. Consistent with this, DJ-1 loss leaves total MGO largely unaltered while increasing MG-H1 adducts — the signature of an enzyme acting on protein-bound modifications rather than on the free dicarbonyl. That said, a contribution from dose cannot be excluded — if the effects of MGO are hormetic, the dicarbonyl burden following GLO1 loss may be deleterious where a smaller change is not. But the opposing phenotypes we observe are most simply explained by the divergent functions of the two enzymes.

DJ-1 is a pleiotropic cytoprotective protein that is upregulated across settings of metabolic duress, including cancer and, as we show here, hepatic steatosis. Its pathophysiological function extends well beyond metabolic disease, with emerging evidence implicating it as a broad oncogenic regulator that promotes tumor initiation and progression through glycation-dependent modification of both histone and non-histone targets (Knorlein et al., 2023; Trujillo and Galligan, 2023; Zheng et al., 2020a). The consequences of MGO adduction are correspondingly varied, spanning functional inhibition, destabilization and proteasomal degradation, and irreversible covalent cross-linking — the fate we observe for CYB5B. Consistently, all these mechanisms are at the center of DJ-1’s hepatoprotective effects. DJ-1 promotes MASLD pathobiology by maintaining several key proteins that all converge onto lipid metabolism and TG storage. On one hand, DJ-1 insufficiency drives loss of lipid import and cytoplasmic binding proteins, such as FABP1 and FABP5, both known to be required for liver steatosis and dysfunction on the other CYB5B, obligate relay electron relay partner of the mARC system. Naturally occurring loss-of-function variant in *MTARC1*, gene encoding mARC protein, are associated with MASLD resistance in humans and corresponding animal studies show this due to impairment of TG accumulation. Loss of FABP1, FABP5 and mARC1 is each independently hepatoprotective, yet none has proved tractable as a drug target. DJ-1 sits upstream of all three, so its inhibition offers a means of disabling the entire module at once — a single node through which several validated but undruggable vulnerabilities become accessible.

Consistent with its emerging role across metabolic and oncological disease contexts, DJ-1 has attracted considerable therapeutic interest, with multiple covalent inhibitors and PROTACs now under active preclinical investigation by our group and others (Inden et al., 2017; Jia et al., 2024; Maksimovic et al., 2021; Tashiro et al., 2018). Importantly, pharmacological DJ-1 inhibition using the covalent inhibitor FM247 phenocopies genetic loss in primary human hepatocytes, suppressing lipid uptake and droplet formation, thereby providing proof-of-concept evidence that the DJ-1–lipid uptake axis is pharmacologically tractable in a physiologically relevant human cellular context. The viability and phenotypic normalcy of *Dj-1*-deficient animals under standard conditions provide meaningful early evidence that short-term systemic DJ-1 inhibition may be pharmacologically feasible without prohibitive on-target toxicity. Ultimately, our study positions aberrant protein glycation not merely as a passive marker of metabolic stress, but as an active and targetable mechanism that co-opts a cytoprotective enzyme to fuel one of the most prevalent and poorly treated liver diseases globally -with implications extending well beyond MASLD.

## Author contributions

R.K. and N.C. designed and performed experiments, analyzed data, and edited the manuscript.

K.N. and Y.X. designed, performed, and analyzed the recombinant CYB5B glycation and MGO-alkyne chemoproteomics experiments, respectively. F.N., P.K.G., and K.A. performed Raman spectroscopy and lipidomics analyses. A.M.P. performed the quantification of MGO/AGE. J.S.K., R.S., V.C., J.O., M.R., and M.P. provided experimental assistance. Z.M. contributed with critical reagents. J.J.G. supervised MGO/AGE quantification. M.R.G. supervised Raman spectroscopy and lipidomics analyses and provided critical reagents. Y.D. contributed with critical reagents and supervised DJ-1i experiments. V.R.S. conceived and supervised the study and wrote the manuscript. All authors read and approved the manuscript.

## Acknowledgments

We thank Hanina Hibshoosh for facilitating access to critical human biological samples. We sincerely thank members of the following core facilities at Columbia University: Oncology Precision Therapeutics and Imaging Core, Molecular Pathology, and Flow Cytometry Core by the Herbert Irving Comprehensive Cancer Center (HICCC); and Flow Cytometry Core by Columbia Stem Cell Initiative. We thank the members of the Institute of Comparative Medicine for animal monitoring and husbandry. N.C. received support from a Fulbright Fellowship for Graduate Studies (Spanish Fulbright Commission), a Postgraduate Abroad Fellowship by the “la Caixa” Foundation (ID 100010434; fellowship code: LCF/BQ/EU22/11930069), a Trainee Associate Member Predoctoral Award from HICCC, and internal funds from the Sylvester Comprehensive Cancer Center at the University of Miami. J.O. was supported by the Trainee Associate Member Postdoctoral Award from HICCC. Z.M. was supported by a NIH/NIGMS MIRA Award R35GM142504. J.J.G. is funded by NIH/NIGMS R35 GM137910 and NIH/NIDDK R01 DK133196. Y.D. is supported by the Josie Robertson Foundation, the Pershing Square Sohn Cancer Research Alliance, the NIH (CCSG core grant P30 CA008748, MSK SPORE P50 CA197, and R21 DA044767), the Parker Institute for Cancer Immunotherapy (PICI), and the Anna Fuller Trust. In addition, the Y.D. lab is supported by Mr. William H. Goodwin and Mrs. Alice Goodwin, the Commonwealth Foundation for Cancer Research, and the Center for Experimental Therapeutics at Memorial Sloan Kettering Cancer Center. M.R.G. is funded by NIH/NIGMS MIRA grant (R35GM150564). M.R.G. was partially supported by the National Science Foundation (NSF CAREER Award No. 2045640). M.R.G. acknowledges the Louisiana State University (LSU) Advanced Microscopy and Analytical Core (AMAC) facility for Raman imaging. V.R.S. is a recipient of the Department of Defense’s Concept Award (W81XWH2010549) and Career Development Award (W81XWH2110377), Rally Foundation’s Independent Scientist Award (20IN31), and Glaser Foundation’s New Investigator Research Award (UM SJG 2022-24). V.R.S is also supported by the American Cancer Society’s Research Scholar Grant (RSG-22-071-01-TBE) and MIRA (R35GM147497) from NIH/NIGMS. Additionally, V.R.S was supported by a faculty development start-up package from the University of Miami and Sylvester Comprehensive Cancer Center and is supported by faculty development funds from the HICCC. This research was funded in part through the NIH/NCI Cancer Center Support Grant P30CA013696 and Columbia University Digestive and Liver Disease Research Center (CU-DLDRC) grant P30DK132710, and using the CU-DLDRC BSCAC, BIC, and OCCC cores.

## Materials and Methods

### Animal studies

All mouse studies were approved by the Columbia University Institutional Animal Care and Use Committee (Protocol #AABV8661). Mice were maintained in the Columbia University Russ Berrie Medical Science Pavilion, under a 12 h light/dark cycle, controlled temperature of 21-24 °C and 50-60% humidity. During breeding and non-experimental maintenance, animals were provided ad libitum access to water and standard mouse chow (PicoLab Rodent Diet 20, #5053). 8–10-week-old C57BL/6J (JAX, #000664) and DJ1^-/-^ (JAX, #006577) male and female mice were purchased from The Jackson Laboratory.

#### Diet-induced obesity and MASLD model

For dietary intervention studies, mice were fed either a standard diet (SD; Research Diets, #D12450K, 10% kcal from fat) with regular water or Western diet (WD; Research Diets, #D12492, 60% kcal from fat) with high-fructose/high-glucose water containing 23.1 g/L D-fructose and 18.9 g/L D-glucose. Where indicated, a 42% kcal fat diet (Envigo, #TD.88137) was used. Body weight was measured longitudinally during the diet intervention. Mice remained on their assigned diets until tissue collection or experimental endpoint.

#### CCl4-induced chronic liver injury and tumor model

For liver injury and tumor induction, mice were maintained on WD for 18 weeks before initiation of chronic carbon tetrachloride (CCl4)-induced liver injury. CCl4 (Sigma-Aldrich, C5326) was diluted 1:20 (v/v) in sterile corn oil to prepare a 5% working solution. Before each injection, mice were weighed, and CCl₄ was administered intraperitoneally at 4 µL of a 5% (v/v) CCl₄ solution per gram of body weight, corresponding to 0.2 µL of neat CCl₄ per gram of body weight (∼ 0.32 g/kg body weight) (Tsuchida et al., 2018). Mice received CCl4 injections once weekly for 25 weeks and remained on their assigned diets throughout the treatment period. At the experimental endpoint, mice were euthanized, and livers were collected. Gross liver morphology was documented by photographing whole livers from wild-type and DJ-1-deficient mice to assess visible tumor burden.

#### AAV8-mediated hepatic *Dj-1* and *Cyb5b* knockdown

For hepatic DJ-1and CYB5B knockdown, AAV8 vectors expressing either control scrambled shRNA or mouse *Dj-1*/*Cyb5b*-targeting shRNA were generated by Vector Biolabs (shAAV-268071, shAAV-256427, respectively). Five-week-old male mice were placed on WD for 12 weeks (for *Dj-1*) or 3 weeks (for *Cyb5b*) and then injected via the tail vein with 200 µL AAV8 at a dose of 1 × 10¹¹ vector genomes per mouse. Following AAV8 administration, mice were maintained on WD for an additional 12 weeks or 3 weeks, respectively, after which liver tissues and plasma were collected for subsequent analyses. Hepatic *Dj-1* and *Cyb5b* knockdown efficiency was confirmed by immunoblotting in liver tissue.

#### Metabolic cage studies

Whole-body energy metabolism was assessed using the Promethion metabolic phenotyping system (Sable Systems International). Before metabolic measurements, mice were singly housed for 24 h to acclimate to the cage environment. After acclimatization, mice were transferred to the metabolic cages and monitored continuously for 2-5 days. Oxygen consumption (VO2), carbon dioxide production (VCO2), respiratory exchange ratio (RER), energy expenditure, food intake, and water intake were measured in real time. Gas exchange was measured using integrated flow-through respirometry modules, and data were sampled every 1-5 min. RER was calculated as VCO2/VO2. Activity was recorded using integrated beam breaks or force sensors, and food and water intake were measured using precision load cells attached to hoppers and sipper tubes.

#### Fecal fat analysis

Fecal samples were collected and the total fecal weight was recorded. A known amount of feces was homogenized in chloroform: methanol (2:1) and incubated at room temperature for 2 h to extract lipids following the Folch extraction method (Folch et al., 1957). Samples were centrifuged at 3,000 × g for 10 min, and the supernatant was mixed with an equal volume of 0.9% NaCl. After a second centrifugation, the upper aqueous phase was discarded, and the lower chloroform phase was transferred to pre-weighed tubes. The solvent was evaporated under vacuum, and lipid mass was determined by subtracting the empty tube weight from the final tube weight. Fecal lipid content was normalized to the initial fecal sample weight.

#### Intraperitoneal glucose tolerance test (IPGTT)

Mice were fasted overnight with free access to water, followed by intraperitoneal injection of glucose (2 g/kg body weight). Blood glucose levels were measured from tail vein blood using a OneTouch UltraMini glucometer (LifeScan, USA) at baseline (0 min) and at 15, 30, 60, 90, and 120 min following glucose administration.

#### Tissue harvest, plasma isolation, and biochemical analysis

Mice were euthanized by CO₂ asphyxiation. Liver and adipose tissues were harvested and either fixed in 10% neutral-buffered formalin, stored in RNAlater for RNA analysis, or flash-frozen and stored at −80°C for protein and biochemical analyses. For plasma collection, blood was collected by cardiac puncture into tubes containing 10 µL of 0.5 M EDTA, incubated on ice for 15 min, and centrifuged at 500 × g for 10 min at 4°C. Plasma supernatant was collected and stored at −80°C until analysis. Plasma biochemical analysis was performed using the HESKA Element DC5X™ Chemistry Analyzer according to the manufacturer’s instructions. Frozen plasma samples were thawed and transferred into 0.5 mL HESKA DRI-CHEM tubes for analysis. Plasma alanine aminotransferase (ALT), cholesterol, and triglyceride levels were measured using analyte-specific HESKA test chips: ALT (#6330-ALT), cholesterol (#6330-CHOL), and triglycerides (#6330-TRIG).

#### Adipokine array analysis

Adipokine profiles of SD-fed Dj-1⁺/⁺ mice and WD-fed Dj-1⁺/⁺ and Dj-1⁻/⁻ mice were assessed using the Proteome Profiler Mouse Adipokine Array Kit (R&D Systems, #ARY013) according to the manufacturer’s instructions, with modifications for fluorescence-based detection. Briefly, array membranes were blocked, and samples were incubated with a cocktail of biotinylated detection antibodies, followed by overnight incubation with the membranes at 4 °C. Following washing, membranes were incubated with IRDye 800CW Streptavidin (LI-COR Biosciences, #926-32230) and imaged using the Odyssey CLx Imaging System (LI-COR Biosciences). Individual adipokines were identified using the manufacturer’s reference array template, and relative adipokine abundance was assessed by comparing corresponding spot intensities across experimental groups.

#### Histology Analysis

Liver and epididymal white adipose tissue were collected at endpoint and fixed in 10% neutral-buffered formalin overnight. For liver histology, samples were collected from the same liver lobe of each animal to minimize sampling variability. Fixed tissues were processed for paraffin embedding, sectioned at 5 µm thickness, and stained with hematoxylin and eosin (H&E) to assess general tissue morphology. Liver sections were also stained with Sirius Red to evaluate collagen deposition and fibrosis.

#### Raman spectroscopy-based assessment of hepatic triglycerides

Hepatic triglyceride (TG) abundance was assessed using Raman spectroscopy. Raman measurements were performed using a Renishaw inVia Reflex spectrometer equipped with a 785 nm excitation laser with laser power of 75 mW, a 50× long-working-distance (LWD) air objective, and a 1,200 lines/mm grating. Flash-frozen liver tissues were cryosectioned into 20 µm sections, mounted on stainless-steel slides, and stored at −80°C until analysis. Raman spectra were preprocessed to remove cosmic-ray artifacts and background signals.

For the hepatic *Dj-1* knockdown experiment, liver tissues collected prior to AAV8 administration (pre-AAV8, n = 2) and from mice administered AAV8-shCtrl (n = 4) or AAV8-shDj-1 (n = 4) were analyzed. Brightfield microscopy was used to identify regions corresponding to lipid droplets (LD) and non-lipid droplet-rich (NLD) regions which were selected for TG quantification. Five Raman spectra were obtained from different spatial locations of each LD and NLD region, yielding 20 spectra for each of the control and *Dj-1* knocked down groups. For the hepatic *Cyb5b* knockdown experiment, liver tissues from mice administered AAV8-shCtrl or AAV8-shCyb5b (n = 4 per group) were analyzed. Twenty-five Raman spectra were collected from different spatial locations of each LD and NLD region, yielding 100 spectra for each of the control and *Cyb5b* knockdown groups. Direct classical least squares (DCLS) analysis was used to estimate relative TG abundance.The Raman spectrum of glycerol tripalmitate (TG 48:0; Sigma-Aldrich, CAS No. 555-44-2) was used as the TG reference spectrum. The spectral region of 832–1899 cm⁻¹ was selected for fitting, and the reference spectrum was linearly interpolated onto the wavenumber axis of the experimental spectra. The resulting DCLS scores were used as a measure of relative TG abundance.

#### Hepatic lipidomic profiling

LC–MS/MS-derived peak areas of annotated lipid molecular species were analyzed using LipidOne v2.3 (https://lipidone.eu/). Lipids were annotated according to the Lipidomics Standards Initiative (LSI) molecular species-level nomenclature. Lipid species with more than 70% missing values were excluded and missing and zero values were imputed using one-tenth to one-twentieth of the minimum abundance of the corresponding lipid species. Data were median-normalized, log₂-transformed, and autoscaled to unit variance. Lipidomic analyses were performed at the lipid class, molecular species, and building-block levels. Principal component analysis (PCA) was performed to assess global differences in lipidomic profiles. Lipid abundances were further analyzed according to acyl chain length and degree of unsaturation. Pairwise comparisons were performed using two-tailed Student’s *t*-tests with false discovery rate (FDR) correction, with adjusted *p* < 0.05 considered statistically significant.

#### Quantification of MGO and AGEs in liver tissue

For MGO quantification, liver tissues from AAV8-mediated knockdown and control mice were homogenized in ice-cold methanol/water (80:20, v/v) supplemented with ^13C₃-MGO as an isotopically labeled internal standard (IS). Tissue homogenates were centrifuged at 14,000 × g for 10 min at 4°C, and the resulting supernatants were subjected to derivatization with o-phenylenediamine (o-PD) for 2 h at room temperature in the dark. Liquid chromatography–tandem mass spectrometry (LC-MS/MS) analysis was performed using a Shimadzu LC system coupled to a Sciex 6500 QTRAP mass spectrometer equipped with an Atlantis dC18 column (2.1 × 50 mm, 3 µm). MGO and its internal standard were detected using multiple reaction monitoring (MRM) transitions of m/z 145 → 77 and 148 → 77, respectively. MGO concentrations were normalized to liver tissue weight.

For quantification of advanced glycation end products (AGEs), liver tissues were homogenized in Tris-HCl lysis buffer supplemented with protease and phosphatase inhibitors, followed by sonication and centrifugation. Soluble proteins (250 µg) were precipitated with acetone at −80°C for 1 h. Protein pellets were resuspended in 50 mM ammonium bicarbonate and subjected to sequential enzymatic digestion with trypsin for 3 h, followed by aminopeptidase digestion overnight at 37°C. The resulting samples were acidified with heptafluorobutyric acid (HFBA) and analyzed by LC-MS/MS under the chromatographic conditions described above. Individual AGEs were quantified using their corresponding isotopically labeled internal standards and normalized to leucine concentration and tissue input.

#### Human liver specimens and analysis of publicly available transcriptomic datasets

Snap-frozen liver tissue specimens from de-identified patients with metabolic dysfunction-associated steatotic liver disease (MASLD) were obtained from the Herbert Irving Comprehensive Cancer Center Molecular Pathology Shared Resource at Columbia University Irving Medical Center. Tissue specimens were stored at −80 °C until protein extraction and immunoblot analysis. DJ-1 and FABP1 protein levels were quantified and normalized to β-actin. The association between DJ-1 and FABP1 protein expression was assessed using Pearson’s correlation analysis. Publicly available human liver transcriptomic datasets (GSE185051, GSE126848, and GSE260666) were obtained from the NCBI Gene Expression Omnibus (GEO). Samples were stratified according to disease status, hepatic steatosis grade (0–3), and fibrosis stage (0, 1–2, and 3–4), based on the clinical and histopathological annotations provided with the respective datasets. Hepatic *PARK7* (DJ-1) expression was compared across disease groups and stages of disease severity. Additionally, relative *CYB5B* transcript expression and the percentage of cells expressing *CYB5B* were assessed across healthy control, metabolic dysfunction-associated steatotic liver (MASL), and metabolic dysfunction-associated steatohepatitis (MASH) groups. Each dataset was analyzed independently.

#### Cell culture and transfection

HepG2, Huh1, HLE and HEK293T cells were obtained from ATCC and authenticated by short tandem repeat (STR) profiling. Cells were maintained in Dulbecco’s modified Eagle medium (DMEM) supplemented with 2 mM L-glutamine, 10% fetal bovine serum (FBS), penicillin-streptomycin, and Plasmocin (5 μg/mL) in a humidified incubator at 37°C with 5% CO₂. Unless otherwise stated, all reagents were purchased from Sigma-Aldrich or Thermo Fisher Scientific. Lentiviral particles were produced in HEK293T cells by co-transfection with psPAX2, pVSV.G, and the target pKLV shRNA construct. HepG2, Huh1 and HLE cells were transduced with lentivirus in the presence of polybrene (4 µg/mL). Stable shRNA-expressing cell lines were generated using pKLV vectors encoding shRNAs targeting DJ-1/PARK7 (5′-GGGTAGCCGTGATGTGGTCAT-3′) or CYB5B (5′-GCAGTACTACATTGGTGATAT-3′). A non-targeting shRNA (5′-GGCCTAAGGTTAAGTCGCCCTCG-3′) was used as a control. For CYB5B rescue experiments, synthetic gBlocks encoding wild-type CYB5B (CYB5B-WT) or a glutamine-substitution mutant (CYB5B-Q) were cloned into the DJ-1-targeting shRNA-expressing pKLV vector to enable simultaneous DJ-1 knockdown and CYB5B expression.

Normal human cryopreserved plateable hepatocytes were obtained from Novabiosis (3 million cells/vial; Lot FOH). Cells were plated on collagen-coated culture plates prepared with 50 µg/mL collagen and maintained in hepatocyte culture medium supplied by the manufacturer, according to the recommended protocol.

#### Preparation of fatty acid/BSA conjugates and lipid treatment

Fatty acid/BSA conjugates used for *in vitro* assays were prepared using previously established methods (Pascual et al., 2021). Briefly, individual fatty acids were dissolved in 0.1 M NaOH to generate 100 mM stock solutions. The mixtures were heated at 85°C with vortexing at 2,000 rpm until fully solubilized. Fatty acid stocks were then added dropwise to 5% fatty acid-free bovine serum albumin (BSA) to achieve a final fatty acid concentration of 5 mM. The mixtures were incubated at 37°C for 30 min to allow conjugation of fatty acids to BSA. The resulting fatty acid/BSA conjugates were filtered through a 0.2 µm membrane and stored at −20°C until use.

For lipid treatment experiments, HepG2 cells were treated with an equimolar mixture of oleic acid (OA), palmitic acid (PA), and linoleic acid (LA) at a final concentration of 50 µM each for 24 h. For short-term fatty acid uptake experiments, cells were treated individually with OA, PA, or LA (50 µM) for 30 min. For *CYB5B* knockdown and rescue experiments, HepG2 cells expressing *CYB5B*-targeting shRNA or DJ-1-targeting shRNA together with either wild-type CYB5B (CYB5B-WT) or mutant CYB5B (CYB5B-Q), along with their respective controls, were treated with a mixture of OA and PA (2:1 molar ratio; 500 µM total fatty acid concentration) for 48 h.

#### BODIPY staining, fatty acid uptake, and flow cytometry

Following lipid treatment, intracellular neutral lipid accumulation was assessed by staining cells with BODIPY 493/503 (2 µM) for 30 min at 4°C, followed by flow cytometric analysis. For linoleic acid uptake assays, HepG2 cells were incubated with 2.5 µM BODIPY-linoleate (Cayman Chemical) for 1 h at 37°C. Fluorescence was quantified by flow cytometry and expressed as mean fluorescence intensity (MFI).

For click chemistry-based fatty acid uptake assays, cells were incubated with alkyne-labeled OA, PA, or LA (50 µM each) for 30 Min. Detection was performed using a modified Click-iT™ HPG Alexa Fluor™ 594 Protein Synthesis Assay Kit protocol (Thermo Fisher Scientific). Following fatty acid incubation, cells were harvested, fixed with 3.7% paraformaldehyde for 15 min at room temperature (RT), and permeabilized with 0.5% Triton X-100 for 20 min at RT. The click reaction cocktail was freshly prepared by combining 1× Click-iT HPG reaction buffer, copper sulfate, Alexa Fluor 488 azide, and 10× Click-iT HPG buffer additive at a ratio of 2000:43:0.5:10, respectively. Cells were incubated with the reaction cocktail for 30 min at RT in the dark, washed once with reaction rinse buffer, and washed twice with PBS containing 3% FBS. Samples were subsequently analyzed by flow cytometry.

#### *In vivo* intestinal fatty acid uptake and flow cytometry

Mice were fasted for 4–6 h before oral gavage. BODIPY-linoleate (50 nmol per mouse) was diluted in sterile olive oil immediately before use. Each mouse received 200 μL of the BODIPY-LA suspension by oral gavage. 45 min following gavage, the jejunum was excised, flushed with ice-cold PBS, opened longitudinally, and cut into 0.5–1 cm segment. Tissue fragments were incubated in calcium- and magnesium-free HBSS containing 10 mM EDTA for 20 min at 37°C with gentle agitation to detach the epithelial layer. The suspension was vigorously shaken by hand, filtered through a 70-μm cell strainer, and washed with FACS buffer.

Single-cell suspensions were stained with a fixable viability dye for 20 min at 4°C, washed, and incubated with fluorophore-conjugated antibodies against CD45 (BD Biosciences, clone 30-F11, 1:400) and EpCAM (Biolegend, clone G8.8, 1:50) for 30 min at 4°C in the dark. Cells were washed twice with FACS buffer and analyzed by flow cytometry. Enterocytes were identified by sequential gating on singlets, live cells, CD45⁻ leukocyte-negative cells, and EpCAM⁺ intestinal epithelial cells. BODIPY fluorescence was quantified as the median fluorescence intensity (MFI) within the EpCAM⁺CD45⁻ population. Samples were acquired on a Sony ID7000 spectral cytometer and analyzed using FlowJo. Gates were set using unstained, single-stained, and fluorescence-minus-one controls where available.

#### Identification of CYB5B glycation sites by mass spectrometry

Recombinant His-tagged CYB5B protein was incubated with 1 mM MGO for 2 h to induce protein glycation *in vitro*, followed by mass spectrometric analysis to identify glycated residues. Proteins were reduced with dithiothreitol (DTT), alkylated with iodoacetamide (IAA), and subjected to tryptic digestion in 2 M urea and 50 mM ammonium bicarbonate. The resulting peptides were acidified, desalted using C18 StageTips, dried by SpeedVac, and reconstituted in 0.1% formic acid for LC-MS/MS analysis.

Raw mass spectrometry data were processed using Spectronaut (v20.5, Biognosys) and searched against the UniProt human protein database using the PULSAR search engine. Cysteine carbamidomethylation was specified as a fixed modification, whereas methionine oxidation, N-terminal acetylation, deamidation (N/Q), CEL/CEA (K/R), and MG-H1 (R) were specified as variable modifications. A maximum of three missed tryptic cleavages was allowed. Peptide identification was performed using a 1% false discovery rate (FDR) threshold and a post-translational modification (PTM) localization probability cutoff of 0.75.

#### Protein structural analysis and solvent accessibility

Structural visualization and solvent-accessible surface area (SASA) analysis were performed using UCSF ChimeraX (v1.11.1) with the crystal structure of human CYB5B (PDB ID: 3NER). Relative solvent accessibility (RSA) for individual amino acid residues was determined by dividing the calculated SASA by the corresponding maximum solvent accessibility values reported by Tien *et al*. RSA values were plotted against amino acid residue positions using R. Arginine residues were highlighted in the RSA plot, and the glycation-sensitive residues R28 and R35 were mapped onto the three-dimensional structure of CYB5B.

#### Cell-based mARC activity assay

Mitochondrial amidoxime-reducing component (mARC) activity was assessed by measuring the conversion of benzamidoxime (BAO) to benzamidine (BA). HepG2 cells stably expressing non-targeting control shRNA (shCtrl), shDJ-1, or shCYB5B were seeded in six-well plates at a density of 5 × 10⁵ cells per well. After 24 h, cells were washed with Hank’s balanced salt solution (HBSS; Sigma-Aldrich, H8264) and incubated with 5 mM BAO (Sigma-Aldrich, 717436) in HBSS supplemented with 10 mM HEPES for 2 h at 37°C. Following incubation, supernatants were collected, clarified by centrifugation, and immediately processed for benzamidine quantification. Benzamidine production was quantified using a fluorescence-based chemical derivatization assay adapted from a previously described method (Ortiz-Hernandez et al., 2019). Briefly, 100 µL of each supernatant or benzamidine standard was mixed with 40 µL of 75 mM glyoxal sodium bisulfite hydrate (TCI, G0154) and 50 µL of 784 mM benzaldehyde prepared in absolute ethanol. The reaction was initiated by adding 100 µL of 10 M NaOH, followed by mixing and incubation for 25 min at room temperature, protected from light. The reaction mixtures were subsequently transferred to a black 96-well microplate, and fluorescence intensity was measured using an Infinite M Plex microplate reader (Tecan, Männedorf, Switzerland) at excitation and emission wavelengths of 320 and 490 nm, respectively. Standard curves were generated using serial dilutions of benzamidine hydrochloride (Sigma-Aldrich, 434760) prepared in HBSS supplemented with 10 mM HEPES in the presence or absence of 5 mM BAO. Supernatants from the corresponding cells incubated without BAO served as background controls. Fluorescence measurements were performed in duplicate, and benzamidine concentrations were determined by interpolation within the linear range of the BAO-containing standard curve following background correction. Benzamidine production was expressed as the concentration of benzamidine (µM) in the collected supernatants.

#### Immunoblot analysis and immunoprecipitation

Cells and tissues were lysed in ice-cold RIPA buffer containing 25 mM Tris-HCl (pH 7.6), 150 mM NaCl, 1% NP-40, 1% sodium deoxycholate, and 0.1% SDS, supplemented with protease and phosphatase inhibitor cocktails (Thermo Fisher Scientific). Lysates were incubated on ice for 30 min with intermittent vortexing and centrifuged at 14,000 × g for 15 min at 4 °C. Supernatants were collected, and protein concentrations were determined using the Bradford assay (Bio-Rad) according to the manufacturer’s instructions. Equal amounts of protein, typically 30 µg, were separated by SDS-PAGE using 4–20% gradient SurePAGE gels (GenScript, #M00656) and transferred onto nitrocellulose membranes (Bio-Rad, 0.2 µm).

Membranes were blocked in LI-COR Odyssey blocking buffer for 1 h at room temperature and incubated overnight at 4 °C with primary antibodies against DJ-1 (Cell Signaling Technology, #2134), FABP5 (Cell Signaling Technology, #39926), FABP1 (R&D Systems, #MAB2964), GFP (Cell Signaling Technology, #2956T), FATP2 (Invitrogen, #PA5-102343), UCP1 (Cell Signaling Technology, #72298T), CYB5B (Proteintech, #15469-1-AP), mARC1/MOSC1 (Proteintech, #25490-1-AP), MG-H1 (Cell Biolabs, #STA-011), CML/CEL (Cell Signaling Technology, #44358), β-actin (Cell Signaling Technology, #3700), and GAPDH (Cell Signaling Technology, #5174). Following washing with TBST, membranes were incubated with appropriate IRDye-conjugated secondary antibodies (LI-COR Biosciences) and imaged using the Odyssey CLx Imaging System (LI-COR Biosciences).

For CYB5B immunoprecipitation, HepG2 cells stably expressing shCtrl or shDJ-1 were treated with vehicle (DMSO) or MGO (3 mM, 5 h). CYB5B was immunoprecipitated from whole-cell lysates using an anti-CYB5B antibody (Proteintech, #15469-1-AP) and Pierce immunoprecipitation beads (Thermo Fisher Scientific, #88803). IgG was used as a negative immunoprecipitation control. Immunoprecipitated proteins and corresponding input lysates were subjected to SDS-PAGE and immunoblot analysis using antibodies against CYB5B and MG-H1 to assess CYB5B abundance, glycation, and the formation of higher-molecular-weight CYB5B-associated species.

#### RNA isolation and quantitative PCR

Total RNA was isolated using the RNeasy Mini Kit (Qiagen, #74106) according to the manufacturer’s instructions. RNA was reverse-transcribed using the LunaScript RT SuperMix Kit (New England Biolabs, #E3010L). Quantitative PCR was performed using TaqMan Gene Expression Master Mix (Thermo Fisher Scientific) with gene-specific TaqMan probes labeled with VIC or FAM fluorophores on an Applied Biosystems QuantStudio 5 Real-Time PCR System. Probes included Park7 (Mm00498538_m1), Fabp1 (Mm00444340_m1), Cd36(Mm00432403_m1), Ppara (Mm00440939_m1), Fasn (Mm00662319_m1), Cpt1a (Mm01231183_m1), Col1a1 (Mm00801666_g1), and Timp1 (Mm01341361_m1). ACTB (#4352341E) and GAPDH (#4352932E) were used as housekeeping genes. Ct values were normalized to ACTB and GAPDH, and relative gene expression was calculated using the 2−ΔΔCT method.

#### Statistical analysis

Statistical analyses and graphical representations were performed using GraphPad Prism (GraphPad Software). Data are presented as mean ± standard error of the mean (SEM), unless otherwise indicated. For in vivo experiments, n represents the number of independent animals, whereas for in vitro experiments, n represents independent biological replicates or replicate wells, as specified in the corresponding figure legends. Comparisons between two groups were performed using a two-tailed unpaired Student’s t-test or an appropriate nonparametric test. Comparisons among multiple groups were performed using one-way or two-way analysis of variance (ANOVA), followed by Tukey’s or Sidak’s multiple-comparison test, as appropriate. Longitudinal body weight measurements were analyzed using repeated-measures ANOVA or two-way ANOVA, as appropriate. Correlations between protein expression levels were assessed using Pearson’s correlation analysis. A P value < 0.05 was considered statistically significant.

Statistical significance is denoted by *, **, ***, and **** for P < 0.05, P < 0.01, P < 0.001, and P < 0.0001, respectively; n.s., not significant.

