## Supplementary Figures for "A glycation-sensitive DJ-1–CYB5B axis drives steatotic liver disease"

### Supplementary Figure 1

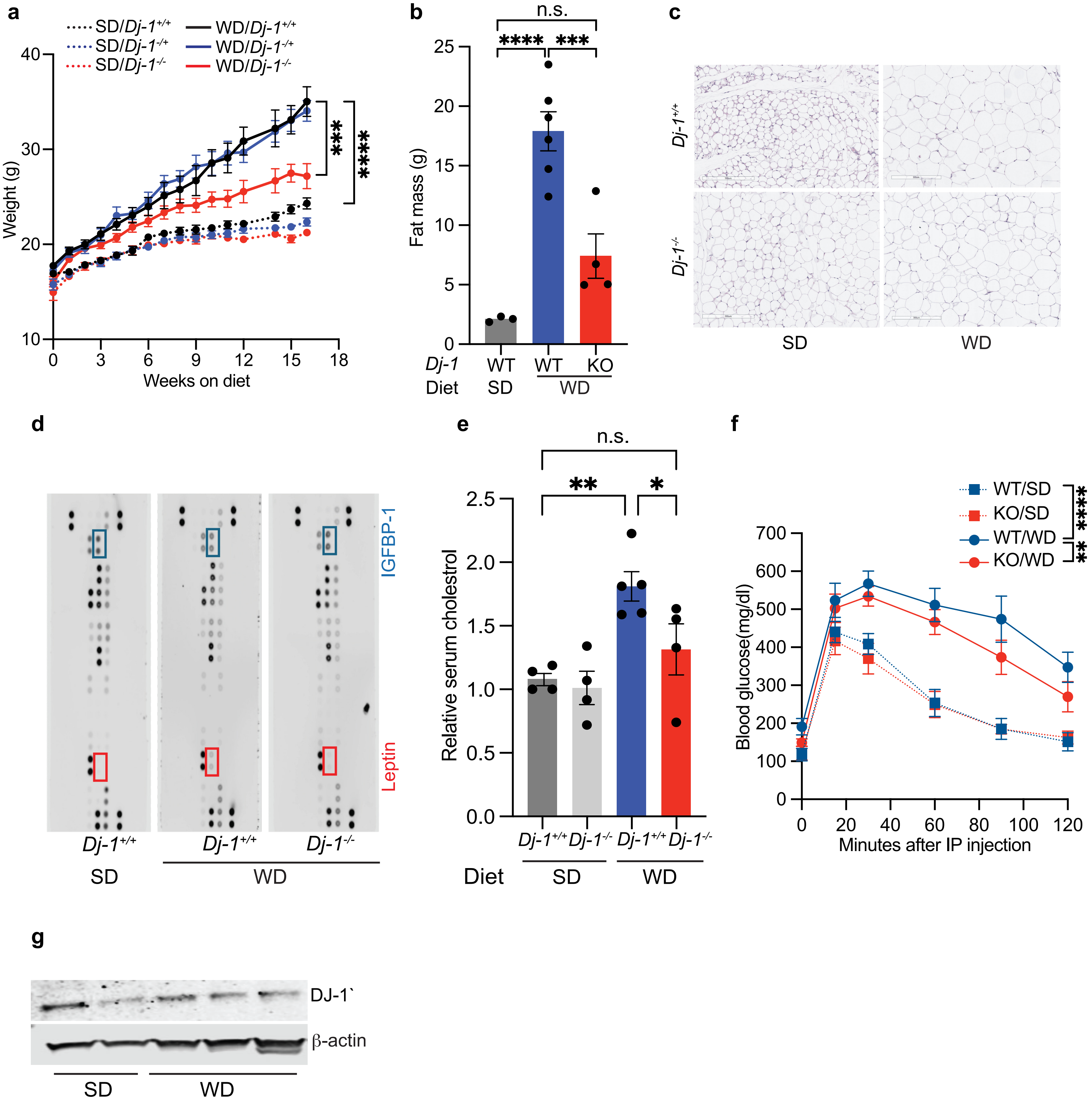

**Supplementary Figure 1: Loss of DJ-1 protects female mice from Western diet–induced obesity and metabolic dysfunction**

**(a)** Body weight progression of indicated female mice maintained on SD or WD *ad libitum* for 18 weeks ($Dj\text{-}1^{+/+}$ SD: n = 7; $Dj\text{-}1^{+/+}$ WD: n = 9; $Dj\text{-}1^{+/-}$ SD: n = 8; $Dj\text{-}1^{+/-}$ WD: n = 8; $Dj\text{-}1^{-/-}$ SD: n = 9; $Dj\text{-}1^{-/-}$ WD: n = 20); **(b)** Fat mass quantification by EchoMRI in indicated female mice challenged with SD or WD ($n \geq 3$); **(c)** Representative H&E-stained adipose tissue sections from female mice described above; **(d)** Abundance of adipokines in sera of SD- or WD-fed mice with indicated *Dj-1* genotype. IGFBP-1 and leptin highlighted; **(e)** Serum cholesterol levels in $Dj\text{-}1^{+/+}$ and $Dj\text{-}1^{-/-}$ mice fed SD or WD, as indicated ($n \geq 4$); **(f)** Intraperitoneal glucose tolerance test (IPGTT) in $Dj\text{-}1^{+/+}$ and $Dj\text{-}1^{-/-}$ mice fed SD or WD *ad libitum*, as indicated ($n \geq 6$); **(g)** Immunoblot showing DJ-1 protein levels in adipose tissue from SD- and WD-fed mice. Data are presented as mean ± SEM. n.s., not significant; $*P < 0.05$, $**P < 0.01$, $***P < 0.001$, $****P < 0.0001$.

### Supplementary Figure 2

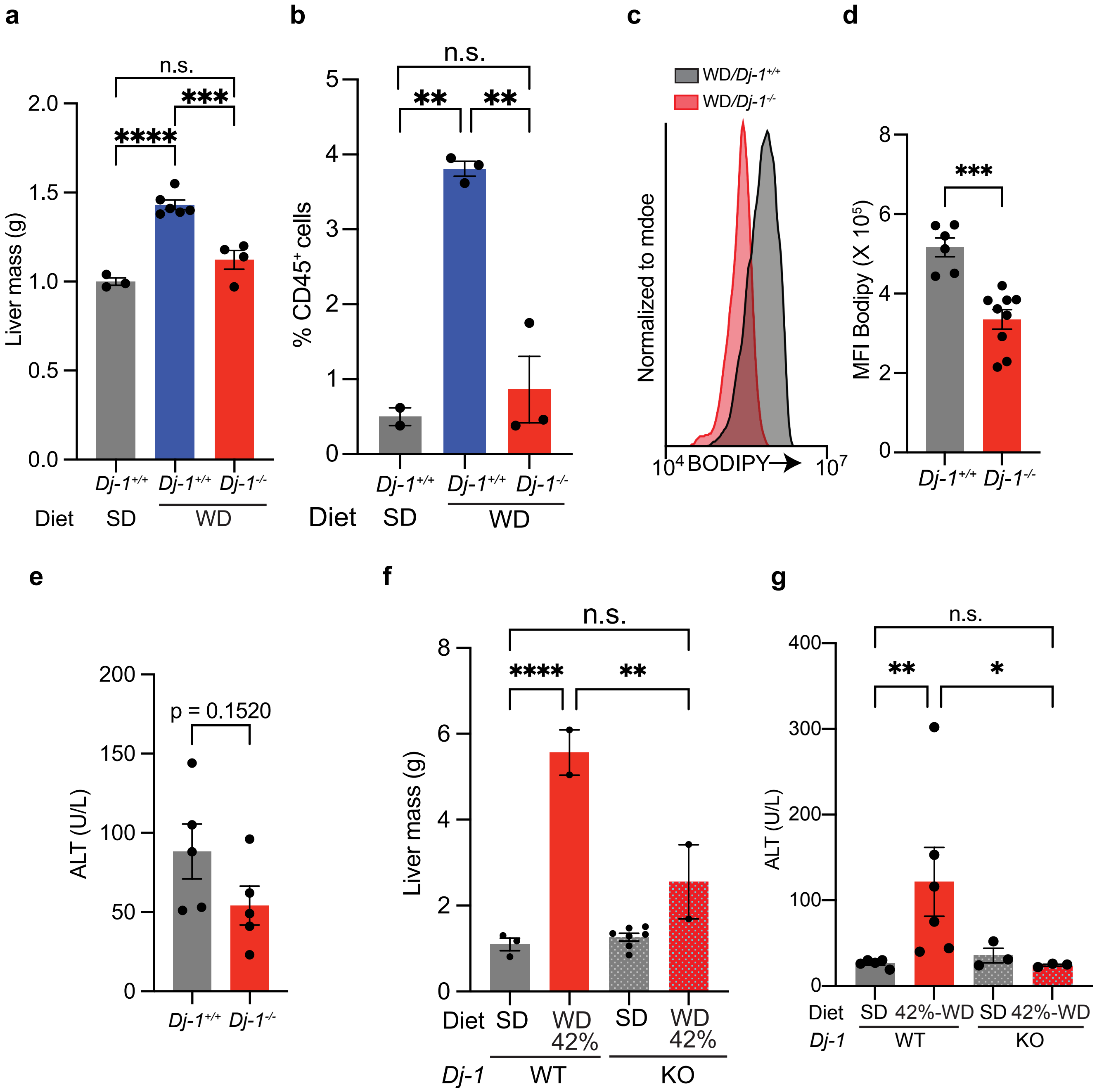

**Supplementary Figure 2: DJ-1 deficiency protects against hepatic steatosis and liver injury.**

**(a)** Weights of livers from SD-fed *Dj-1*$^{+/+}$ mice (n = 3), WD-fed *Dj-1*$^{+/+}$ mice (n = 6), and WD-fed *Dj-1*$^{-/-}$ mice (n = 4); **(b)** Flow cytometric quantification of hepatic $CD45^{+}$ cells in SD-fed wildtype (n = 2), WD-fed wildtype (n = 3), and WD-fed *Dj-1*$^{-/-}$(n = 3) mice; **(c & d)** BODIPY fluorescence intensity in hepatocytes isolated from WD-fed *Dj-1*$^{+/+}$ and *Dj-1*$^{-/-}$ mice; **(e)** Plasma ALT levels in wildtype and *Dj-1* KO (n = 5) mice challenged with WD diet ( n = 5); **(f)** Liver weights in wildtype and *Dj-1* KO mice fed SD or 42% high fat WD; **(g)** Plasma ALT levels in wildtype and *Dj-1* KO mice fed SD or 42% WD *ad libitum* (n $\geq$ 3). Data are presented as mean ± SEM. n.s., not significant; $*P < 0.05$, $**P < 0.01$, $***P < 0.001$, $****P < 0.0001$.

### Supplementary Figure 3

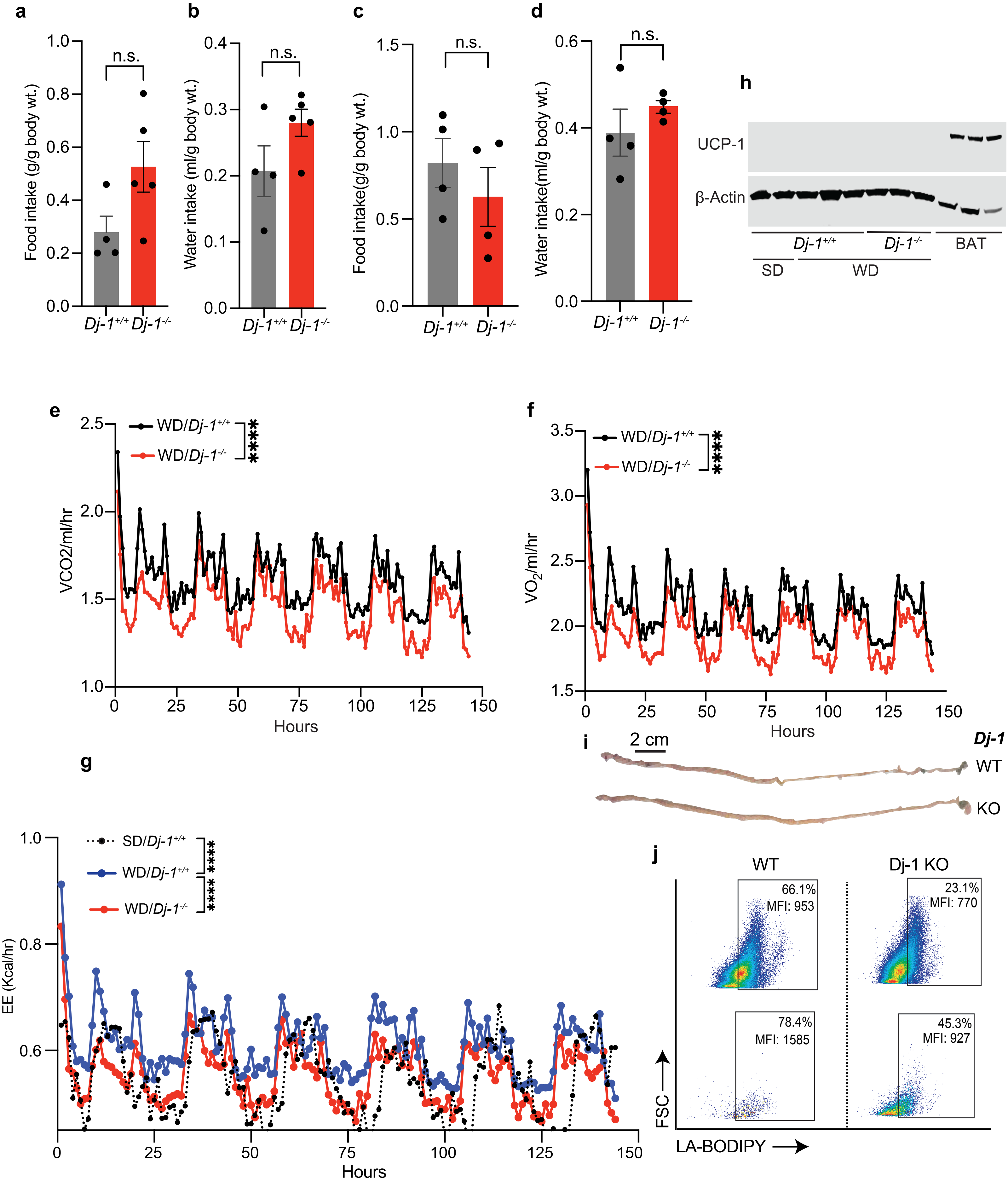

**Supplementary Figure 3: *Dj-1* deficiency alters energy metabolism and reduces intestinal fatty acid uptake.**

**(a–d)** Food intake **(a, c)** and water intake **(b, d)**, normalized to body weight, in SD- or WD-fed male **(a, b)** and female **(c, d)** mice with indicated *Dj-1* genotype ($n \geq 4$); **(e–g)** Metabolic cage-based measurement of $VCO_2$; **(e)**, $VO_2$ **(f)**, and energy expenditure **(g)** in SD- or WD-fed male animals with indicated *Dj-1* status ($n = 4$); **(h)** Immunoblot showing UCP1 protein levels in indicated tissue, with brown adipose tissue (BAT) used as a positive control; **(i)** Representative gross image of small intestines from WT and *Dj-1* KO mice fed WD; **(j)** Flow cytometry plots showing BODIPY-labeled LA-BODIPY uptake in intestinal enterocytes isolated from WD-fed WT and *Dj-1* KO mice. Data are presented as mean ± SEM. n.s., not significant; $*P < 0.05$, $**P < 0.01$, $***P < 0.001$, $****P < 0.0001$.

### Supplementary Figure 4

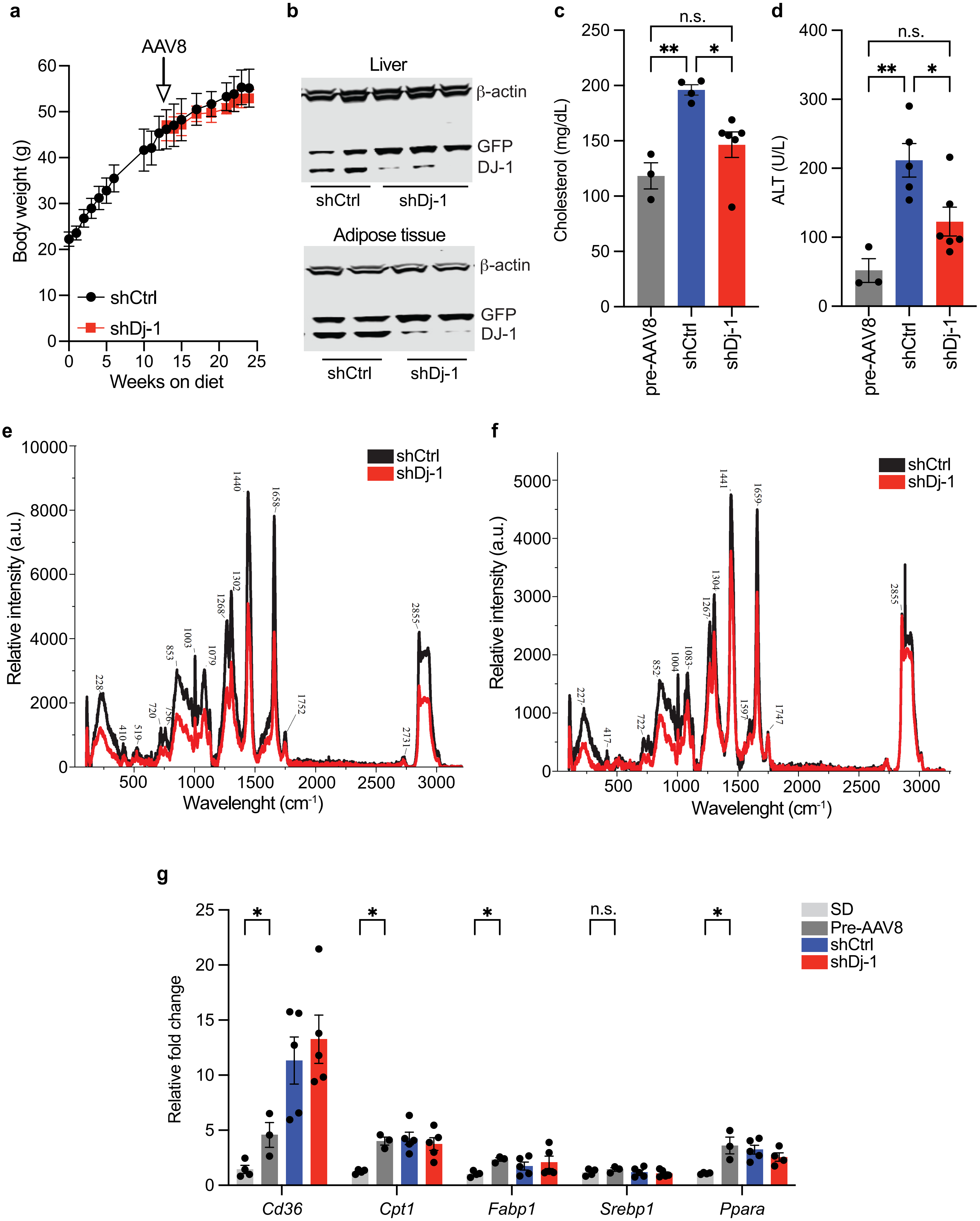

**Supplementary Figure 4: Validation and metabolic consequences of hepatocyte-specific DJ-1 silencing.**

**(a)** Body weights of WD-fed mice administered AAV8-shCtrl or AAV8-shDj-1 (shCtrl: $n = 5$; shDj-1: $n = 8$); **(b)** Immunoblots showing GFP and DJ-1 protein levels in liver and adipose tissue harvested from indicted mice; **(c & d)** Serum cholesterol **(c)** and ALT **(d)** levels in indicated WD-fed mice (pre-AAV8: $n = 3$; shCtrl: $n = 4$; shDj-1: $n = 6$); **(e–f)** Representative Raman spectra of droplet free **(e)** and droplet **(f)** regions of livers of indicated WD-fed mice; **(g)** Relative hepatic mRNA expression of indicated lipid metabolism genes from stated SD- or WD-exposed livers (SD: $n = 4$; pre-AAV8: $n = 3$; shCtrl: $n = 5$; shDj-1: $n = 5$). Data are presented as mean ± SEM.: n.s., not significant; *$P < 0.05$, **$P < 0.01$, ***$P < 0.001$, ****$P < 0.0001$.

### Supplementary Figure 5

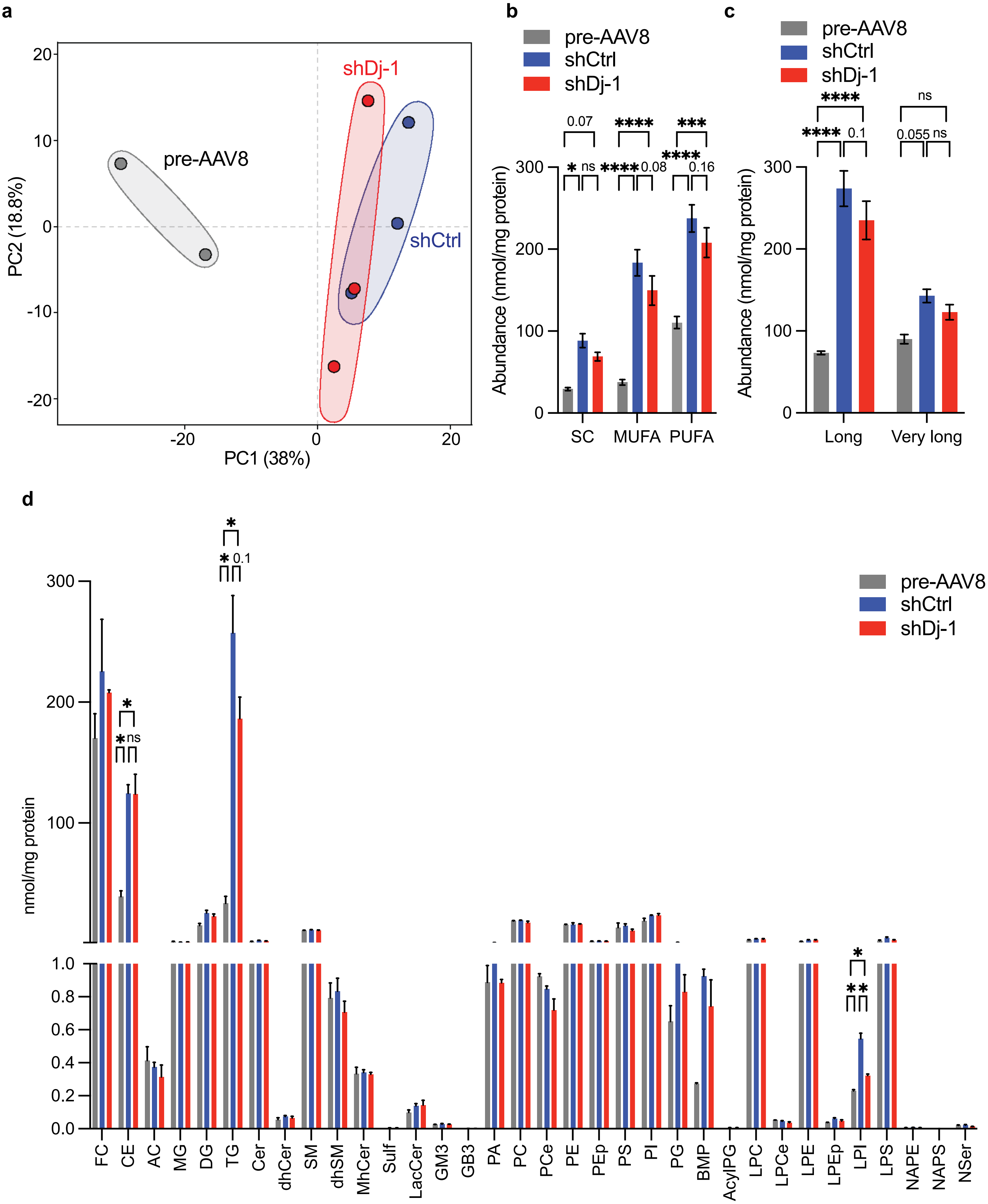

**e**

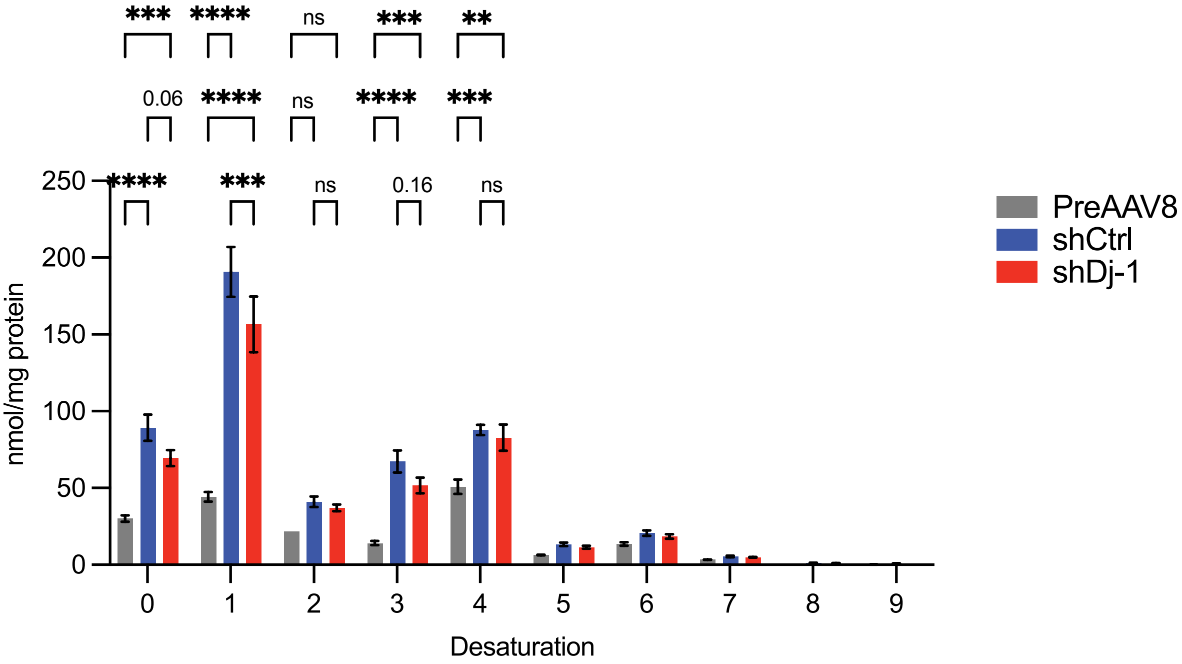

*** **** ns *** **
0.06 **** ns **** ***
**** *** ns 0.16 ns
250
200
150
100
50
0
nmol/mg protein
0 1 2 3 4 5 6 7 8 9
Desaturation
PreAAV8
shCtrl
shDj-1

**Supplementary Figure 5: Hepatic lipidomic profiling following DJ-1 depletion.**

**(a)** Principal component analysis of hepatic lipidomic profiles in pre-AAV8 ($n = 2$), shCtrl ($n = 3$), and shDj-1 ($n = 3$) groups (related to Fig. 2a); **(b & c)** Lipid abundance stratified by desaturation **(b)** and acyl chain length **(c)** in indicated livers; **(d)** Abundance of individual hepatic lipid classes in indicated animals. FC, free cholesterol; CE, cholesteryl ester; AC, acylcarnitine; MG, monoacylglycerol; DG, diacylglycerol; TG, triacylglycerol; Cer, ceramide; dhCer, dihydroceramide; SM, sphingomyelin; dhSM, dihydrosphingomyelin; MhCer, monohexosylceramide; Sulf, sulfatide; LacCer, lactosylceramide; GM3, monosialodihexosylganglioside; GB3, globotriaosylceramide; PA, phosphatidic acid; PC, phosphatidylcholine; PCe, ether phosphatidylcholine; PE, phosphatidylethanolamine; PEp, plasmalogen phosphatidylethanolamine; PS, phosphatidylserine; PI, phosphatidylinositol; PG, phosphatidylglycerol; BMP, bis(monoacylglycero)phosphate; AcylPG, acylphosphatidylglycerol; LPC, lysophosphatidylcholine; LPCe, ether lysophosphatidylcholine; LPE, lysophosphatidylethanolamine; LPEp, plasmalogen lysophosphatidylethanolamine; LPI, lysophosphatidylinositol; LPS, lysophosphatidylserine; NAPE, N-acylphosphatidylethanolamine; NAPS, N-acylphosphatidylserine; NSer, N-acylserine; **(e)** Lipid abundance stratified by degree of desaturation (number of double bonds). Data are presented as mean ± SEM. n.s., not significant; $*P < 0.05$, $**P < 0.01$, $***P < 0.001$, $****P < 0.0001$.

### Supplementary Figure 6

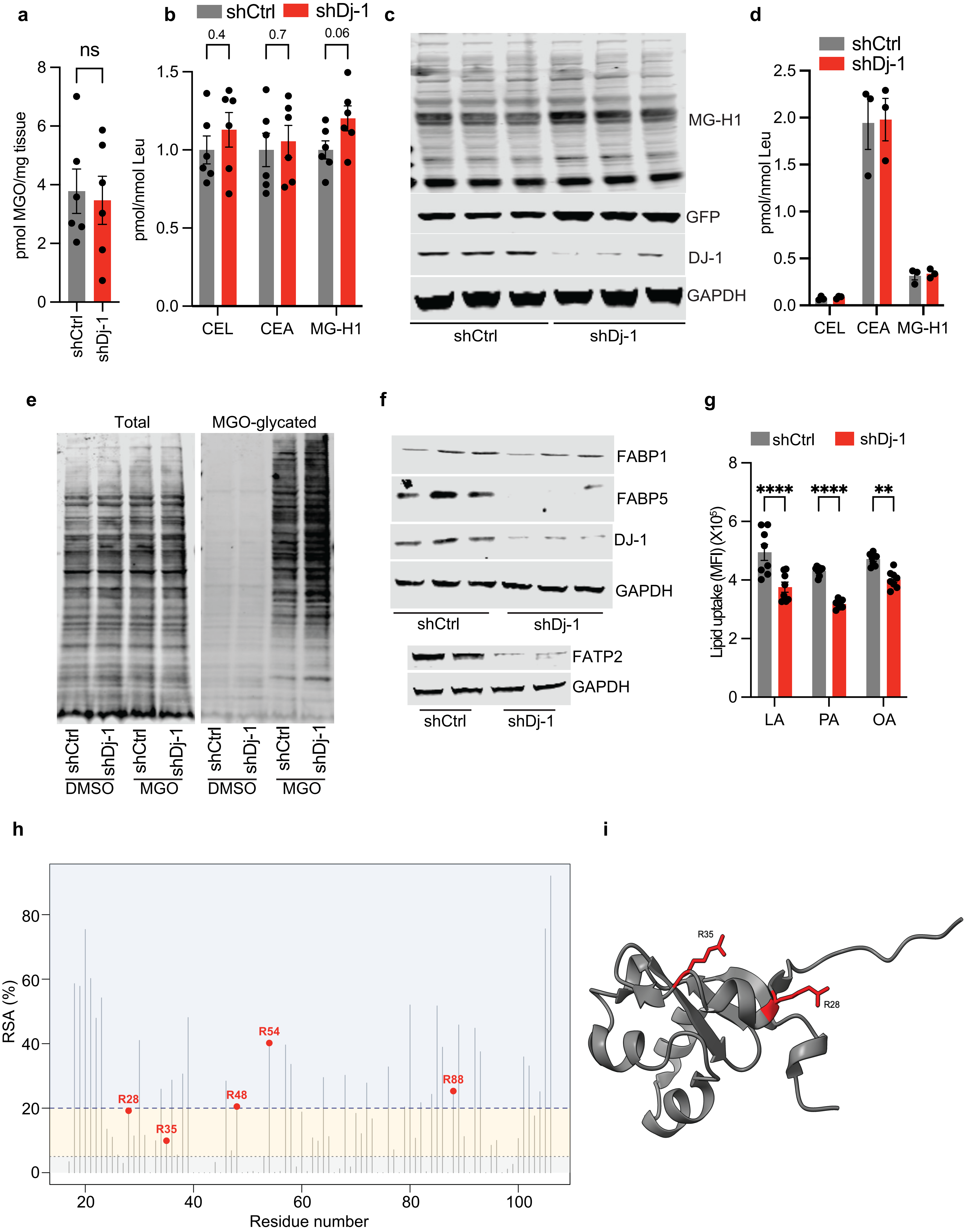

**Supplementary Figure 6: DJ-1 depletion alters protein glycation and fatty acid uptake.**

**(a & b)** Hepatic MGO and AGE levels in WD-fed mice administered with shCtrl- and shDj-1-encoding AAV8 (n = 6); **(c)** Immunoblot showing MG-H1, GFP, and DJ-1 in liver tissue from WD-fed mice administered AAV8-shCtrl or AAV8-shDj-1; **(d)** Quantification of circulating glycation products in shCtrl and shDj-1 groups (n = 3); **(e)** Immunoblot showing total and MGO-glycated proteins in DMSO- or MGO-treated HepG2 cells transduced with shCtrl- and shDJ-1-encoding lentivirus; **(f)** Hepatic FABP1, FABP5, DJ-1, and FATP2 protein levels in WD-fed mice administered AAV8-shCtrl or AAV8-shDj-1; **(g)** Flow cytometric quantification of uptake of indicated fatty acid in *DJ-1*-proficient or deficient hepatic cells (50μM, 30Mins); **(h)** SASA analysis of CYB5B; **(i)** Structural mapping of CYB5B highlighting the glycation-sensitive residues R28 and R35. Data are presented as mean ± SEM. n.s., not significant; $*P < 0.05$, $**P < 0.01$, $***P < 0.001$, $****P < 0.0001$.

### Supplementary Figure 7

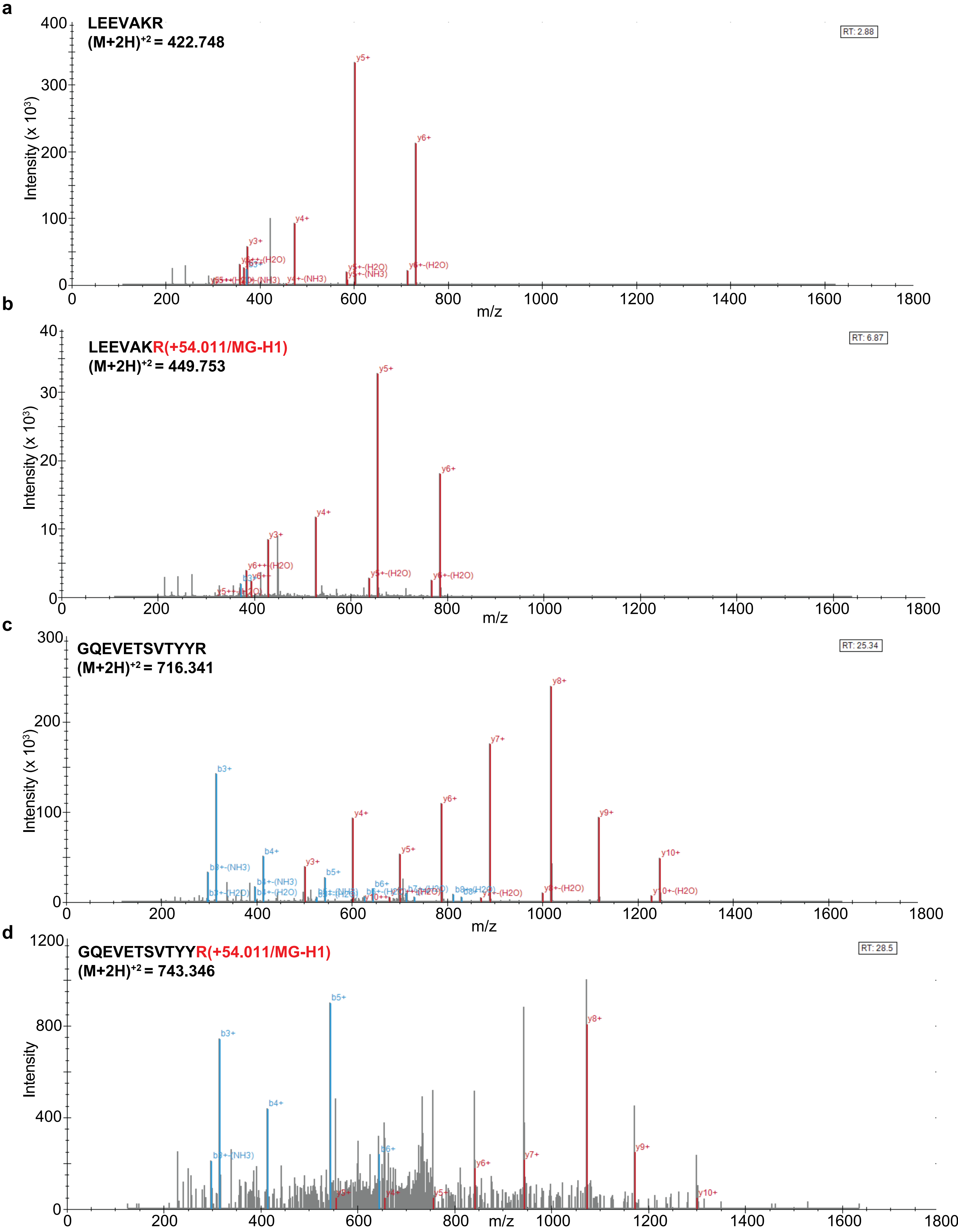

**Supplementary Figure 7: Mass spectrometric identification of MGO-induced glycation at CYB5B residues R28 and R35.**

**(a–d)** Representative mass spectrometry spectra of the unmodified and glycated CYB5B peptides containing R28 and R35.

### Supplementary Figure 8

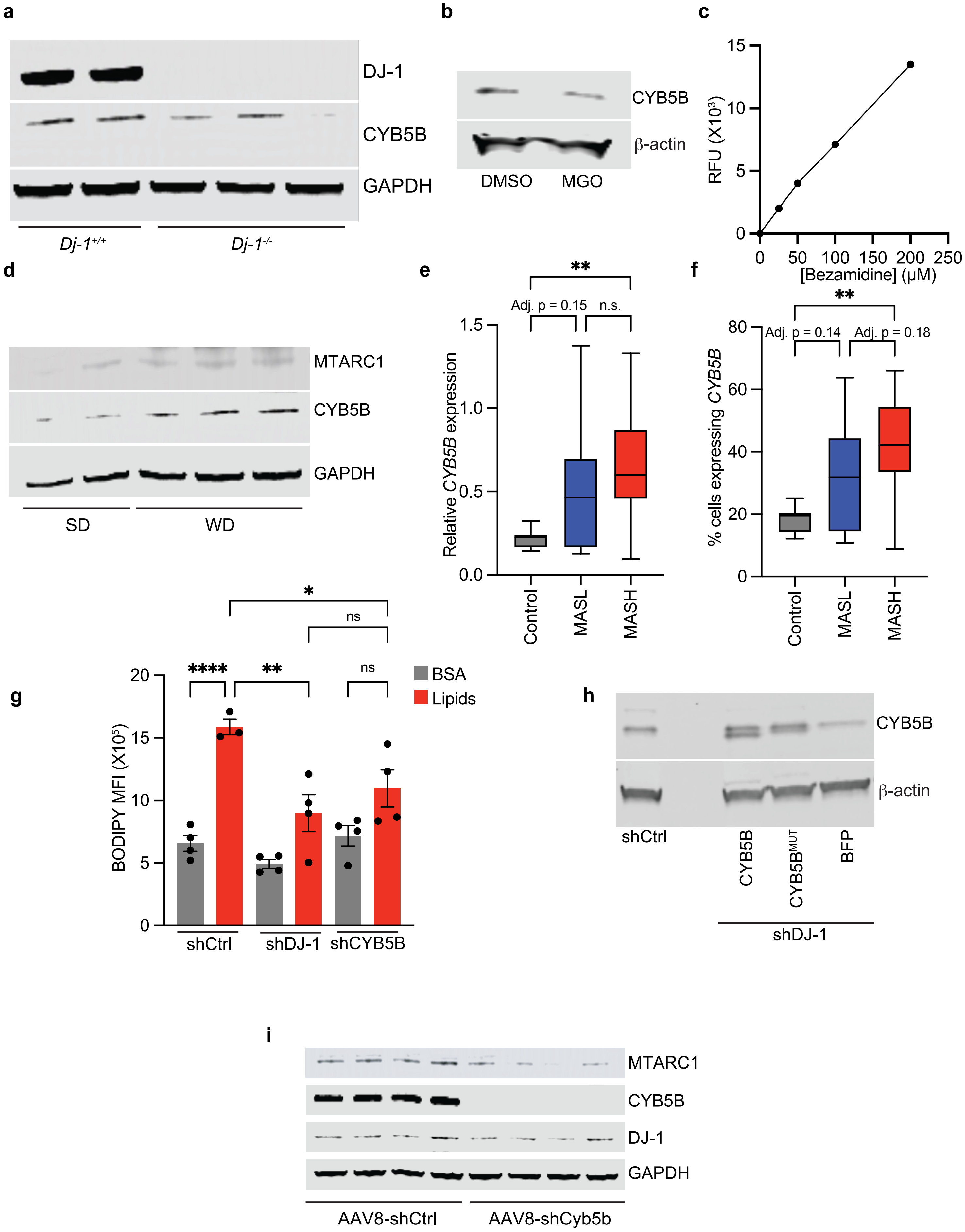

**Supplementary Figure 8: Regulation of CYB5B and MTARC1 by DJ-1.**

**(a)** Immunoblot showing DJ-1 and CYB5B protein levels in WD-fed $Dj\text{-}1^{+/+}$ and $Dj\text{-}1^{-/-}$ mice; **(b)** Immunoblot showing CYB5B protein levels following DMSO or MGO treatment (3mM, 5h); **(c)** Standard curve for benzamidine quantification using benzaldehyde-based fluorescence assay; **(d)** Immunoblot showing MTARC1 and CYB5B protein levels in livers of SD- and WD-fed mice; **(e)** Relative *CYB5B* transcript expression in human control, MASL, and MASH groups; **(f)** Percentage of cells expressing CYB5B across control, MASL, and MASH groups; **(g)** BODIPY mean fluorescence intensity in indicated HepG2 cells; **(h)** Immunoblot confirming CYB5B overexpression; **(i)** Immunoblot showing MTARC1, CYB5B, and DJ-1 protein levels in livers of mice administered AAV8-shCtrl or AAV8-shCyb5b. n.s., not significant; $**P < 0.01$; adjusted P values are shown where indicated.

### Supplementary Figure 9

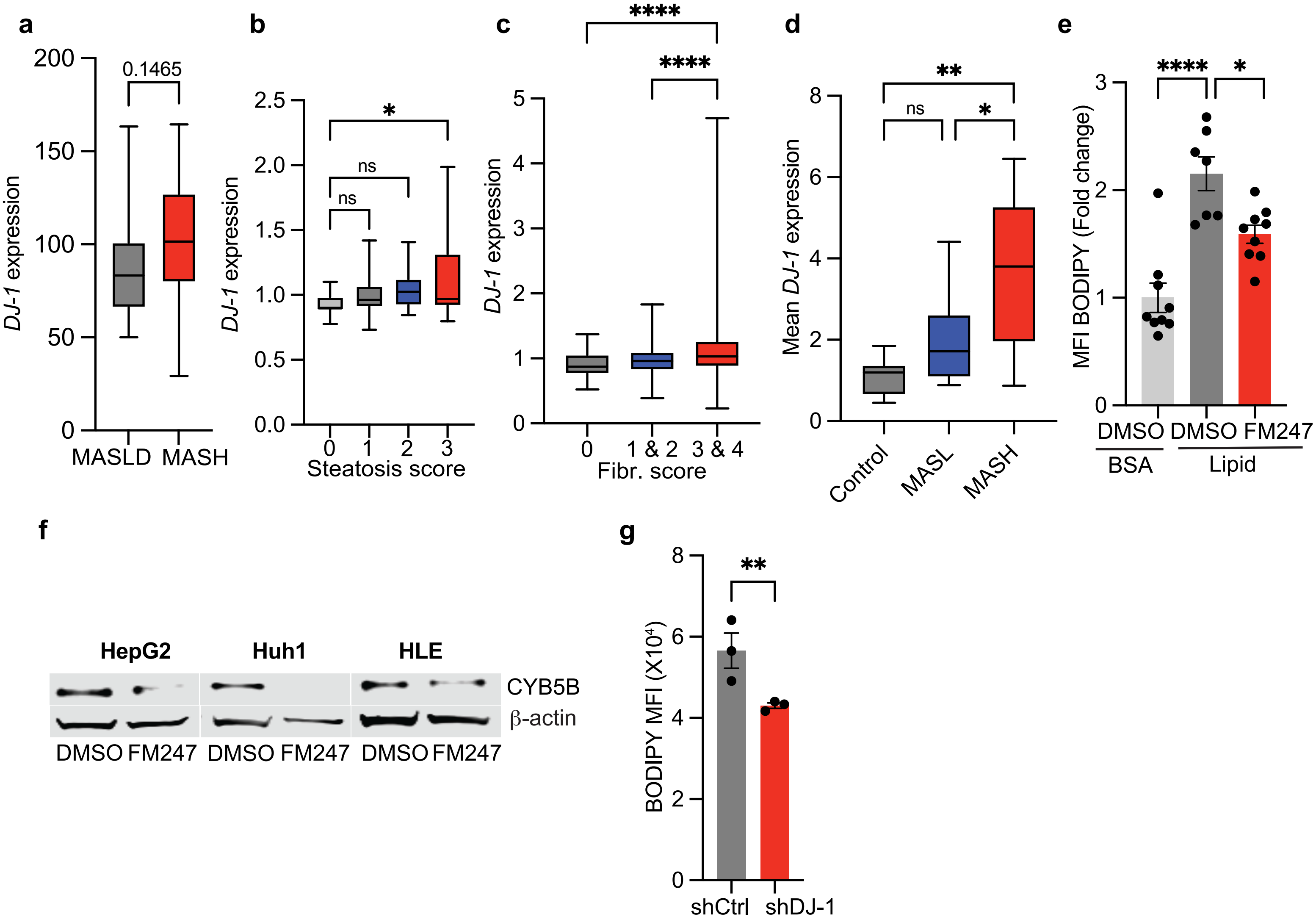

**Supplementary Figure 9: DJ-1 expression is associated with human MASLD severity and lipid accumulation in hepatic cells.**

**(a)** *DJ-1* expression in human MASLD and MASH cohorts; **(b)** *DJ-1* expression stratified by hepatic steatosis score (0-3); **(c)** *DJ-1* expression stratified by fibrosis score (0, 1-2, and 3-4); **(d)** Mean *DJ-1* expression in human control, MASL and MASH groups; **(e)** Relative BODIPY MFI in HepG2 cells exposed to BSA or a lipid mixture(OA/PA/LA, 50 $\mu$M each, 24 h) and treated with DMSO or FM247 (5 $\mu$M, 24 hours); **(f)** Immunoblot showing CYB5B protein levels in HepG2, Huh1, and HLE cells treated with DMSO or FM247(5 $\mu$M, 24 hours); **(g)** Flow cytometric quantification of BODIPY fluorescence in shCtrl and shDJ-1 expressing HepG2 cells ($n = 3$). Data are presented as mean ± SEM. n.s., not significant; $*P < 0.05$, $**P < 0.01$, $***P < 0.001$, $****P < 0.0001$.

**Supplementary Table 1. Macronutrient and fatty acid composition of experimental diets.**

Detailed ingredient, macronutrient, energy, and fatty acid composition of the standard diet (SD; D12450K), Western diet (WD; D12492), and 42% Western diet (42% WD; TD.88137) used in this study.

**Supplementary Table 2. Hepatic lipidomic profiling following DJ-1 depletion.**

Quantitative lipidomic data showing the concentrations (nmol/mg) and relative molar abundances (mol%) of individual lipid classes and lipid species in pre-AAV8 (n = 2), AAV8-shCtrl (n = 3), and AAV8-shDj-1 (n = 3) mouse livers. Lipid class abbreviations are provided in a separate worksheet.
